# Antimicrobial proteins as indicators of embryonic preparation and accommodation for a lifelong animal-bacterial partnership

**DOI:** 10.64898/2026.12.10.772966

**Authors:** Lisa Rouressol, Viridiana Avila-Magaña, Yongzhao Guo, Xiao-Meng Hu, Nicolina G. Ranieri, Mark S. Ladinsky, Stella Baldwin, Victoria J. Orphan, Edward G. Ruby, Oleg Simakov, Margaret McFall-Ngai

## Abstract

We used the *Euprymna scolopes*/*Vibrio fischeri* light-organ symbiosis to ask how embryogenesis prepares an animal’s immune system for initial colonization by its symbiotic partners. Applying high-throughput chromosome conformation capture (Hi-C), with transcriptomic and proteomic profiling, we determined regulatory patterns underlying expression of key genes. In both squid and mice, for which we mined an existing database, the tissues that are destined to house symbionts strongly upregulated expression of genes encoding antimicrobial proteins (AMPs) immediately before hatching or birth. This finding points to evolutionary conservation of important developmental events that prepare hosts for their initial interaction with the microbial world. Using confocal microscopy, we focused on galaxin (EsGal1), a well studied light-organ-specific AMP. We characterized biogeographic patterns of its transcript and protein distribution in developing tissues both during and after embryonic development. Just before hatching, EsGal1 was targeted to crypt epithelial nuclei, where it was retained both in uncolonized juveniles and in juveniles colonized by wild-type (WT) *V. fischeri*; however, colonization by non-luminescent (i.e., Δ*lux*) derivatives resulted in its loss. NanoSIMS experiments and TEM showed that dark mutants are defective in import of outer membrane vesicles (OMVs) from WT *V. fischeri* into host epithelia. These data provide evidence that symbiont cells and/or their bioluminescence are not necessary for normal retention of galaxin, and (ii) a deficiency in Δ*lux*-OMV biochemistry, not OMV concentration, underlies their defect in galaxin nuclear localization. This study provides evidence that late-stage embryonic and postembryonic activities of AMPs are closely associated with normal establishment of animal symbioses.

**Significance statement:** Our data provide evidence for evolutionary conservation of expression of genes encoding antimicrobial proteins (AMPs) in nascent symbiotic tissues at the last stages of embryogenesis. In both the squid-vibrio model and mammals, host AMPs are post-embryonically required for normal symbiont specificity and recruitment from the environment, as well as persistent colonization of tissues. In humans, 2-5% of preterm-birth infants die of necrotizing enterocolitis that is linked to an imbalanced microbiome; our findings here suggest that lack of late-stage AMP production may be causal. Together, the data are consistent with the hypothesis that, because of lack of AMPs at critical levels before late-stage embryogenesis, animal host tissues do not create the ecological environment necessary to select and manage a healthy microbiome.

## Introduction

All vertebrates and many invertebrates acquire their co-evolved microbial partners anew each generation, *i.e*., by ‘horizontal’ or ‘environmental’ transmission [for review, see (2)]. Aquatic environments often support a free-living stage of the symbionts, derived from adult hosts, which provide reservoir populations that colonize juveniles. In contrast, terrestrial animals have developed parental or nest-mate facilitated transmission, as air generally will not support sufficient numbers of a free-living population of symbionts to colonize the host efficiently. Despite these differences, in both aquatic and terrestrial symbioses, hosts select their partnering microbes against a rich background of non-symbiotic microorganisms in their environments. How does embryogenesis prepare the nascent symbiotic tissues, and are there evolutionarily conserved processes that promote selection of the symbionts?

Although few data are available addressing these questions, the studies on this subject have shown that the immune system is likely involved, as it is the element that shapes animal interactions with the microbial world [for reviews, see (3–6)]. Several reports describe evidence that the cellular and tissue development of the mammalian fetal immune system occurs throughout embryogenesis. For example, a recent study in rhesus macaques profiled late-gestational changes in immune blood cells (7). While antimicrobial proteins and peptides (AMPs), as well as epithelial cells that interact with the microbiome, were not a focus of that contribution, other studies have reported that a few AMPs are expressed during embryogenesis (8), notably transient expression in the fetal and neonatal mouse gut epithelia (9). In addition, the role of antimicrobials in shaping the microbiome during embryogenesis has been reported in the basal metazoan *Hydra* spp., which demonstrates the evolutionary conservation of this feature across the animal kingdom (10). Also, in recent years several studies have shown that AMPs become key features in the host-microbe interactions established during early postembryonic development (11–14). These findings suggest that animal epithelia prepare for microbial colonization by activating antimicrobial defenses, which help protect developing tissues and may influence the host’s earliest interactions with its partnering microbes.

As is common in biology, complex processes, such as development, are often studied in model systems, an approach that is now used widely in the study of animal symbioses (15, 16). The light-organ symbiosis between the Hawaiian bobtail squid *Euprymna scolopes* and its specific bioluminescent symbiont *Vibrio fischeri* has several features that make it a powerful model to investigate evolutionarily conserved features of embryonic preparation for, and postembryonic responses to, host-microbe partnership. This binary symbiotic system, which has been studied for nearly 40 years [for reviews, see (17, 18), is experimentally manipulable at all stages of the host’s life history. In addition, while genetic modification of the host is in early development, molecular manipulation of *V. fischeri*, the sole symbiont, has been used for decades to define the signaling and nutritional dialogue between the partners. This natural model system shares several highly conserved features with vertebrate-gut microbiomes (19). The one-to-one host-bacterial interaction in the squid-vibrio association has offered new perspectives for the study of communication between microbes and their hosts, from sponge to human.

The early stages of the squid host’s life history are ideal for characterizing the onset of a symbiosis. The embryonic period of the host is ∼20 days (20), during which time the host develops physical features that promote the colonization of the symbiotic organ at hatching [Fig. 1*A*; (21)]. About halfway through embryogenesis, the surface of the nascent light organ begins to develop ciliated fields that will facilitate selection and positioning of *V. fischeri* cells for entry into host tissues. Also in mid-embryogenesis, the first of three independent crypts that will form on each side of the organ begins to invaginate from the surface. Because the light organ is bilobed, three crypts develop on each side of the organ, resulting in six crypts in total. These crypts, designated C1, C2, and C3, according to their order of formation on each side of the organ, subsequently develop sequentially, resulting in crypts of differing maturity at hatching [Fig. 1*B*; (21)]. With this anatomical and morphological preparation, upon hatching the juvenile light organ will recruit its symbionts from the surrounding seawater within hours [for review, see (17)]. This challenging process occurs in a seawater environment with only a few hundred *V. fischeri* cells/ml in a background of ∼ a million non-symbiotic bacterial cells/ml. Within minutes of hatching, the superficial ciliated light-organ epithelia respond to peptidoglycan shed from members of the bacterioplankton by releasing copious amounts of mucus with a rich array of AMPs [for review, see (17)]. This response is mediate by EsPGRP4, a membrane peptidoglycan-recognition protein (22). Gram-negative bacteria aggregate in antimicrobial-protein (AMP)-rich mucus just above the pores (23). If *V. fischeri* cells are present, they become the only species in the aggregate within a couple of hours. During that time, the *V. fischeri* cells in the aggregates attach to host cilia (24) and induce higher levels of antimicrobials (25), and with residence in the aggregates, *V. fischeri* turns on genes to confer resistance to AMPS. Then, after 2-3 h in the aggregates the cells chemotax down an AMP-rich migration path from the pores to the crypt spaces. In either the presence or absence of *V. fischeri*, no other bacteria survive beyond the pores. The colonizing symbionts trigger the shut-down of AMP-rich-mucus secretion from the surface (26) and the cell-death mediated regression of the superficial ciliated fields (27, 28). Relevant here is that either whole *V. fischeri* cells or their OMVs alone can induce these phenotypes (29).

**Fig. 1.**
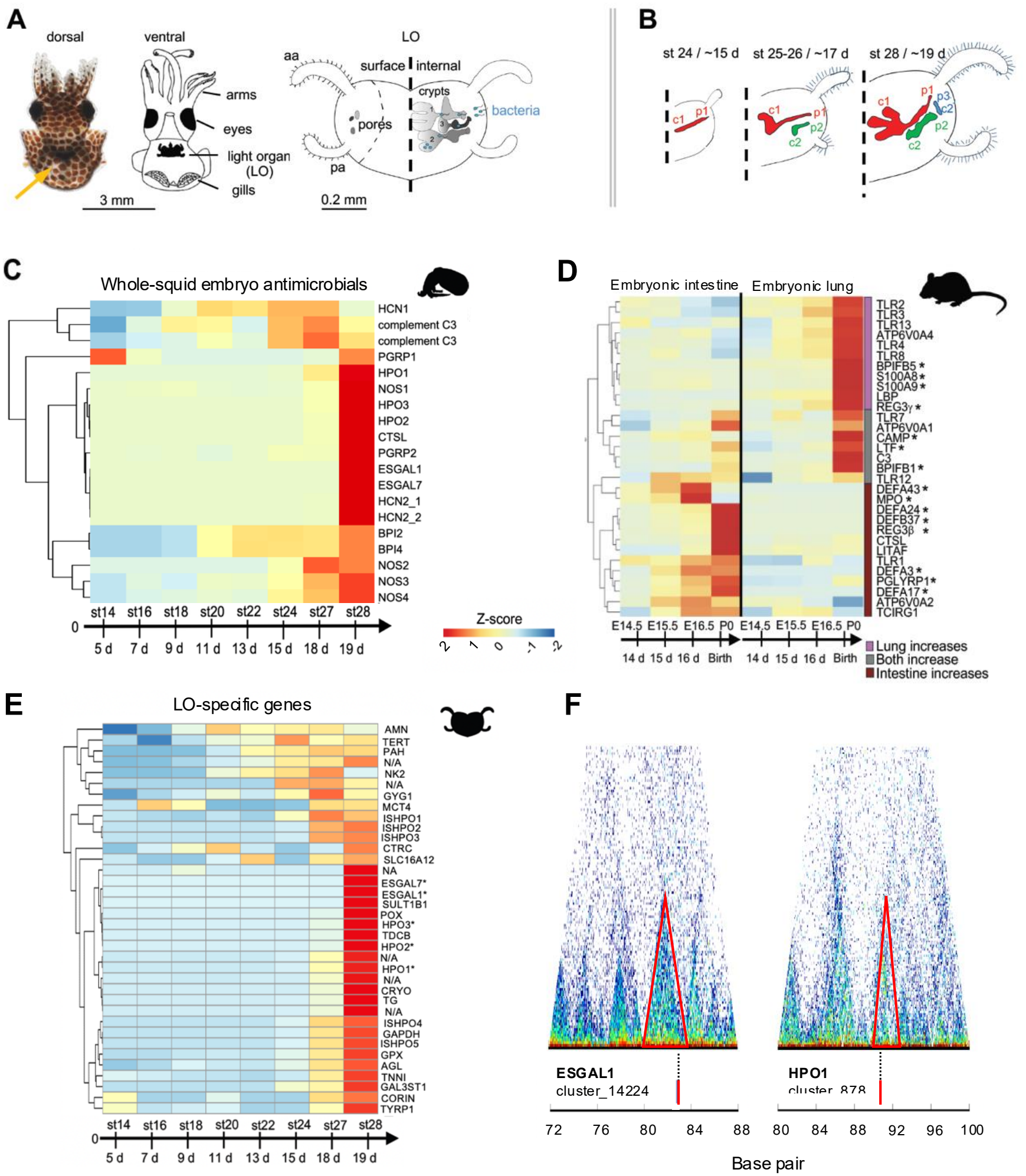
Diagrams depicting the features of the symbiotic system and analyses of genes encoding AMPs during the last days of embryogenesis in the squid host and the mouse. (*A*) Left: Dorsal and ventral views of the juvenile light-organ (LO) position in the body cavity of *Euprymna scolopes*. Right: the relationship and features of the external and internal light-organ tissues. Anterior (aa) and posterior (pa) appendages on the LO surface entrain *V. fischeri* cells to a region above the 3 pores on either side of the organ surface. Once aggregated, these nascent symbiont cells then migrate into the deep crypts where they grow to fill the crypt spaces. The light organ is bilobed, three crypts develop on each side of the organ, resulting in six crypts in total. These crypts, designated C1, C2, and C3 according to their order of formation on each side of the organ, subsequently develop sequentially, resulting in crypts of differing maturity at hatching (*B*) The LO-crypt structure of embryos shows the sequential development of the three crypts on one side of the LO, with crypt 1 (C1) developing first, stage (st) 24 / ∼15 d, followed by crypt 2 (C2), st 25-26 / ∼17 d, and lastly, crypt 3 (C3), st 28 / ∼19 d; p1, p2, p3 corresponds to pores 1, 2, 3 leading to each of the crypts. (*C*) Heatmap showing the late-stage upregulation of the expression of genes encoding AMPs during late embryogenesis of *E. scolopes*, from st 24 / ∼15 d to st 28 / ∼19 d. (*D*) Heatmap showing the increase in late-stage expression of genes encoding AMPs (embryonic day E14.5 to P0 birth) in mice embryo intestine and lungs. Analysis of bioinformatic data; see Materials and Methods for details of access. (*E*) Heatmap of LO-specific genes revealing the high expression of five AMPs at stage 28, ∼ 2 d before hatching. n/a = no annotation; AMPs are indicated in (*D*) and (*E*) with an asterisk (*). (*F*) Hi-C map showing that genes encoding a galaxin and a halide peroxidase (HPO), while occurring on different chromosomes, share similar activity patterns on the genome, indicating that this pattern is not unique to galaxin. Red triangles represent TADs (Topologically Associated Domains) and the red bar shows the position of galaxin and HPO on the genome (bp = base pair). Nomenclature of embryonic stages from Lee et al. 2009. Gene names associated with abbreviations in the heat maps, Table S1.

Here we characterized the patterns of *E. scolopes* AMP gene expression during the embryonic and early postembryonic periods and compared these patterns with those occurring in a mammalian model system. We then focused on the analysis of an *E. scolopes* AMP protein of the galaxin family because it: (i) is highly expressed during embryogenesis and postembryonically; (ii) is the best characterized host AMP in the squid-vibrio system; (iii) has molecular characters that are consistent with AMP activity, specifically high levels of di-cysteines and basic isoelectric points; and (iv) is highly effective AMPs against a variety of Gram-positive and -negative bacterial species (30, 31). We described the spatio-temporal patterns of galaxin gene expression and protein production during embryogenesis and then during postembryogenesis. In juvenile animals, we characterized the impact of *V. fischeri* colonization by either wild-type or dark mutants or Δ*lux, i.e.,* lacking the genes that encode the luminescence proteins *luxCDABEG*. Dark mutants were of interest because light production is the principal ‘currency’ of this symbiotic association. In addition, the Δ*lux* mutant is defective in triggering most of the recognized symbiont-induced host phenotypes, from gene expression to symbiont-driven postembryonic development of the host organ.

Taken together, these data demonstrate embryonic anticipation of the juvenile’s hatching into a bacteria-rich environment, a strategy that fosters recognition and accommodation by both the host and symbiont partner.

## Results

### Embryos of Squid and Mouse Share the Late-Stage Upregulation of Genes Encoding Antimicrobial Proteins in Tissues That Will Harbor a Microbiome

We analyzed the transcriptome of *E. scolopes* whole embryos at 8 stages of embryogenesis, from stage (st) 5 (∼5 d postfertilization) to st28 (∼19 d), just before hatching (20). We abstracted all those annotated to encode antimicrobial proteins (AMPs) and determined when in embryogenesis they were expressed (Fig. 1*C*). This array of AMPs included 8 families of proteins: galaxins (ESGAL), halide peroxidases (HPO), nitric oxide synthases (NOS), complement (C3), bactericidal permeability increasing proteins (BPI), hemocyanins (HCN), cathepsin L (CTSL), and peptidoglycan recognition proteins (PGRP) [for review, see (17)]. Over 90% of these AMPs were expressed at their highest level in the last or penultimate stage of development, *i.e*., just prior to hatching (Fig. 1*C*; Table S1).

To compare these results with the pattern of AMP expression in embryonic mouse tissues, we analyzed the single-cell transcriptomic dataset of He et al. (32) for intestine and lung, two organs that will eventually harbor a complex microbiome (33, 34). The mouse embryos share the same pattern during embryogenesis as squid (Fig. 1*D*; Table S1); that is, in both intestine and lung there was an increase in expression of genes encoding AMPs and other immune-related proteins just prior to birth (*i.e*., E15.5-E16.5).

Like the mouse intestine and lung, the squid light organ becomes persistently colonized by its microbiome soon after naissance (35); however, the developing squid light organ is too small to separate from the embryo. Thus, to distinguish light-organ specific AMPs, we examined adult transcriptomes for genes specifically expressed in their light organ (36–38) and determined their expression across embryogenesis. (Fig. 1*E*; Table S1). Many of these genes were also upregulated in the latest stage of embryogenesis, including all those encoding light-organ specific AMPs, with two members of the galaxin family (EsGal1 and -7) and three halide peroxidases (HPO_1, -2, and -3). We focused our subsequent studies on these two families of light-organ AMPs, beginning with an analysis of their genomic position.

The *E. scolopes* galaxin family of proteins is encoded by ten genes (30, 31). The four that are active in the light organ include the light-organ specific EsGal1 and -7, as well as the non-specific EsGal-8 and -9 (31); all of these are encoded by genes restricted to chromosome 1. In contrast, the three HPO-encoding genes, HPO_1, -2, and -3, were restricted to chromosome 6. Using high-throughput chromosome conformation capture (Hi-C), we found that the light organ ESGALs and HPOs, while occurring on different chromosomes, share similar conformational patterns on the genome by being located at TAD (Topologically Associated Domain) boundaries (Fig. 1*F*). These shared architectural features suggest that both sets of loci reside within genomic regions with comparable regulatory organization during light-organ development.

We also noted the upregulation in late-stage embryogenesis of genes encoding two other notable proteins that are not directly antimicrobial: the proton pump VH-ATPase (Fig. S1*A*) and the light-sensitive opsin (Fig. S1*B*). Most of the AMPs of the newly hatched squid have activity optima at low pH; VH-ATPase acidifies the AMP-rich regions of the light organ, *e.g*., mucus, ducts and crypts, promoting their activity in selective recruitment and colonization (31). Opsin is likely involved in the detection of light production by symbiotic *V. fischeri*. All major components of the visual transduction cascade, including opsin, are expressed in the light organ (39), and the presence of a symbiont carrying the bioluminescence-encoding *lux* operon is the largest driver of host gene expression induced by symbiosis (40). Thus, like AMPs, the expression of these two genes is also increased just before hatching (Fig. S1), apparently in anticipation of their upcoming role in the onset of a normal symbiotic colonization.

### EsGal1 Gene Expression and Protein Production in the Light Organ Begin During Embryogenesis

We next focused on EsGal1 in embryonic light organs, using hybridization-chain-reaction *in situ* (HCR) and immunocytochemistry (ICC) to localize: (i) the expression of the transcript and (ii) the presence of the protein from the onset of organogenesis (at about mid-embryogenesis) to hatching (Fig. 2). A Western blot against soluble protein extracted from 200 hatchling light organs recognized a single protein subunit at ∼11 kD (Fig. S2*A*). ICC labeling detected EsGal1 in the cell cytoplasm of light-organ crypt epithelia around st21 (∼ d 12; Fig. 2*A*), closely after the beginnings of invagination of the first pair of crypts (21); the negative control in ICC showed undetectable labeling (Fig S2*B*). Several stages after the onset of its cytoplasmic ICC labeling, gene expression of the EsGal1 protein was detected in crypt epithelia (Fig. 2*B*), suggesting that while transcription occurs at very low levels, a translated, more stable protein accumulates in the crypt spaces.

**Fig. 2.**
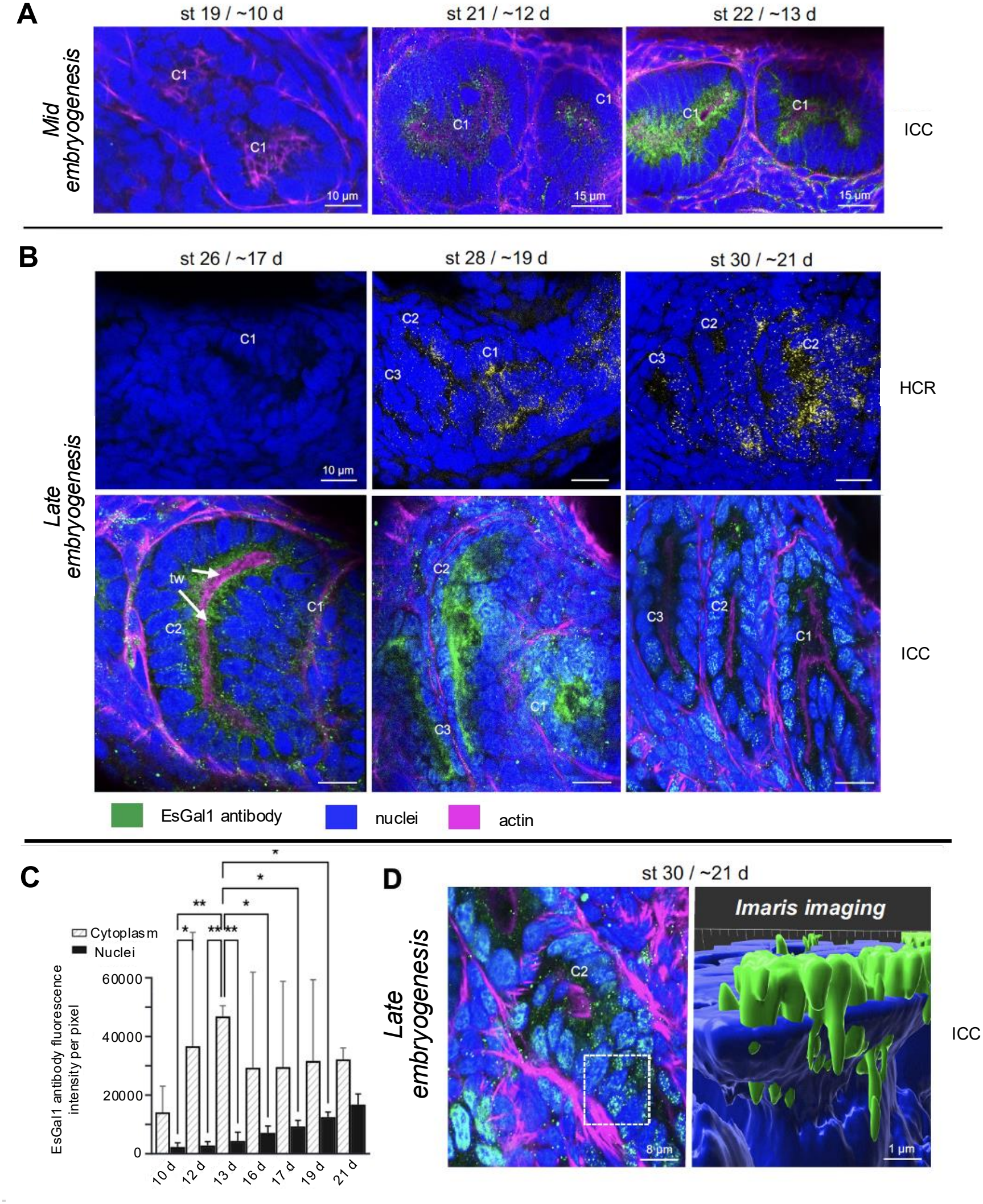
Confocal images revealing the location and abundance of gene expression and protein production of galaxin (EsGal1) during embryonic development. (*A*) Mid-embryogenesis: The EsGal1 protein is undetectable through the first half (left) of embryonic development, is first detectable just over about half-way through as crypt 1 begins to form (middle), and becomes abundant in the cytoplasm of crypt 1 over the next days (right). (*B*) Late embryogenesis, upper panels: the labelling of genes encoding EsGal1 is detectable by HCR only a few days before hatching. Lower panels, the protein continues to increase in abundance in the crypt-cell cytoplasm as crypt 2 develops in late-stage embryogenesis (left). Then, with the initial development of crypt 3 (middle), EsGal1 is first detected in the nucleus and cytoplasm, with highest labelling in crypts 1 and 2. Slightly later in development the majority of the detected EsGal1 is in the crypt cell nuclei (right). (*C*) Per-pixel counts of fluorescent intensity in the cytoplasm and nuclei of EsGal1 in WT through embryogenesis. For all condition, each data point represents a biological replicate, N=5 (5 animals within the same clutch). Comparisons between multiple groups were analyzed using one-way ANOVA with Tukey multiple comparisons test. Count analysis of galaxin fluorescence intensity was done using the function Analyze/Measure on the software Fiji (Image-J). (*D*) Higher magnification images of EsGal1 localization during late-stage embryogenesis. Left: a confocal image. Right: a portion of the confocal image (white square) was subjected to analysis by Imaris, which created a 3-D image confirming that EsGal1 is within the nucleus. C1, C2, C3, epithelial cells of crypts 1, 2 and 3; tw, pink, actin-rich terminal web of the cytoplasm; green, FITC-labeled secondary to the EsGal1 antibody; yellow, HCR probe to EsGal1 transcripts; blue, TO-PRO-3 nuclear stain; pink, rhodamine phalloidin, actin; n=10 for animals for each condition; 2 clutches, 5 animals/clutch.

Quantification of EsGal1 immunofluorescence showed distinct temporal patterns between the cytoplasmic and nuclear compartments; cytoplasmic labeling increased during early embryogenesis and subsequently decreased, whereas nuclear labeling increased from ∼d 17 through hatching (Fig. 2*C*). Imaris imaging analysis produced a 3-D rendered localization of EsGal1 that confirmed the protein occurs in both the cytoplasm and nucleus (Fig. 2*D*). To determine if nuclear localization was unique to the galaxin AMP, we similarly localized HPOs, another family of highly expressed AMPs in hatchling light-organ crypt cells (Fig. 1*C*); they were restricted to the cytoplasm throughout embryogenesis, although they appeared to associate closely with the nuclear envelope (Fig. S3).

### Nuclear Localization of EsGal1 Persists Through Maturity but Is Lost after Colonization by a Dark Mutant

Despite their similar light-organ expression pattern during embryonic development, (Fig. 1*E*), after hatching, the EsGal1 and HPOs show a divergent expression in response to symbiotic conditions. Specificially, compared to aposymbiotic animals, EsGal1 gene expression increased following colonization (Figs. S4 and S5). Interestingly, relative to its WT parent, colonization by a dark mutant (Δ*lux*) derivative increased expression even more (see Table S3 for strain descriptions). In contrast, light-organ colonization by either strain gene decreased the expression of the HPOs (Fig. S4). These results indicate that different AMPs exhibit distinct expression patterns in response to post-embryonic interactions with bacteria.

After hatching, ICC continued to detect EsGal1 protein in the crypt-cell cytoplasm and nuclei of both aposymbiotic (Fig. 3*A*, left) and wild-type (WT) -colonized organs (Fig. 3*A* middle, upper and lower). To confirm that this nuclear localization of EsGal1 persists after establishment of the adult symbiosis, we analyzed the proteome of isolated nuclei of adult light-organ central cores, which consist of only the crypt epithelia and connective tissue that support the symbionts. The large number of nuclei in this preparation provided sufficient material to rank the proteins by abundance. EsGal1 was among the top 2% of the proteins in the adult nuclei, occupying 17^th^ position (Table S4) out of the 870 proteins that were detected; the top 16 were principally proteins typically abundant in animal nuclei (*e.g*., histones and ribonucleoproteins). These proteome data provide independent support for the finding of persistence and abundance of EsGal1 within host nuclei after symbiont colonization.

**Fig. 3.**
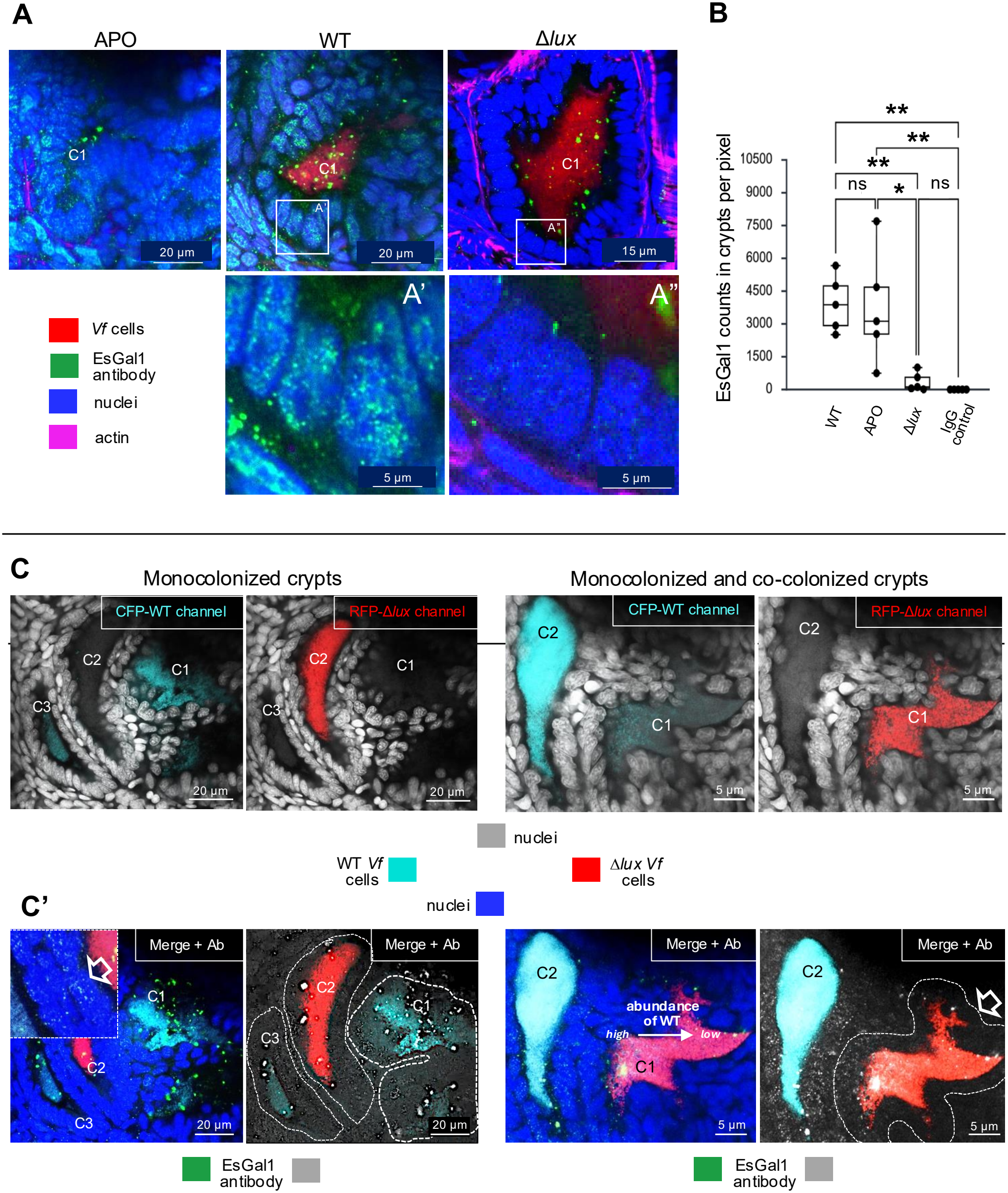
EsGal1 galaxin protein in the light-organ crypts of aposymbiotic (APO) juveniles, or juveniles that were colonized by either wild-type (WT) or a non-bioluminescent derivative (Δ*lux*) of *V. fischeri* (*Vf*), 24 h after hatching. (*A*) Confocal images of antibody labelling of EsGal1 protein in crypt-1 epithelium. *Left/middle*: the nuclei and cytoplasm of APO and of WT-colonized animals had abundant antibody labelling, as well as some in the crypt spaces. *Right*: in contrast, in Δ*lux*-colonized animals, labelling was almost undetectable in crypt-cell nuclei, but had similar levels of labeling in the crypt spaces as WT. (*A’*, *A”*) Higher magnification of nuclei of crypts with abundant labelling of EsGal1 in WT colonized animals (*left*) and lower levels of labelling of Δ*lux* nuclei (*right*). (*B*) Per-pixel counts of fluorescent particles of EsGal1 label in the crypt nuclei of WT, APO, and Δ*lux* juveniles. For all condition, each data point represents a biological replicate, n=5 animals from the same clutch. Comparisons between multiple groups were analyzed using one-way ANOVA with Tukey multiple comparisons test. Count analysis of galaxin particles was performed using the function Analyze Particles on the software Fiji (Image-J). (*C*) Confocal images of mono- and co-colonized crypts. Using a 50:50 inoculum of WT (labelled with CFP, cyan) and Δ*lux* (labelled with RFP, red) cells, each crypt was either monocolonized by one of the two strains, or co-colonized by both strains. (*C’*) Confocal images of crypts in (*C*) treated with EsGal1 antibody. *Left*: in Δ*lux* monocolonized crypts abutting WT colonized crypts, antibody labelling (green/gray) is detected in some nuclei (inset arrow, far left). *Right*: in regions of a co-colonized crypt where WT is in low abundance, antibody labelling is not detected in the nuclei (arrow, far right). C1, C2, and C3, epithelial cells of crypts 1, 2 and 3; green/gray, FITC-labeled secondary to the EsGal1 antibody; blue, TO-PRO-3 nuclear stain; n= 10 for each condition.

The continued nuclear labeling in crypt cells of aposymbiotic animals (Fig. 3*A*) suggested that post-hatch persistence of EsGal1 protein not only does not require colonization by *V. fischeri* but also may help maintain the host tissue in a state receptive to a future symbiont encounter. To further explore this possibility, we determined EsGal1 labeling in light organs colonized by Δ*lux* (see Table S3 for strain descriptions). This mutant colonizes the crypts normally over the first days of the symbiosis but is deficient in symbiont-induced changes in gene expression, including the gene encoding EsGal1 (40), and in the induction of host developmental phenotypes (41). We found that animals monocolonized by this mutant have significantly lower levels of EsGal1 in the nuclei of their crypt cells (Fig. 3*A*, right, upper and lower; Fig. 3*B*). These data are consistent with EsGal1 priming aposymbiotic animals for colonization but requiring *V. fischeri* cells encoding the lux operon for continued localization of EsGal1 in cell-cell nuclei. When animals are co-colonized with equal inocula of WT and Δ*lux* strains, crypts will either become monocolonized with one of the strains or colonized by both strains. We found that the presence of WT *V. fischeri* cells that carry the *lux* operon in the colonized crypts would provide some complementation of adjacent crypts colonized solely by the dark mutant (Fig. 3*C*). In a co-colonized crypt, we observed higher levels of nuclear labeling in regions with higher proportion of the WT strain than in regions dominated by the Δ*lux* strain (Fig. 3*C’*). This dominant effect suggested that the carriage of the *lux* operon is associated with symbionts that produce a signal that maintains EsGal1 in the crypt nuclei.

### Dark mutants Are Defective in Their Association with Host Cells

Following the observation of Δ*lux* symbionts fail to maintain EsGal1 localization, we aimed to determine the key differences between WT and Δ*lux* symbionts in their relationship to the host cells. Analysis of TEM images revealed that the crypts of WT-colonized animals have denser microvilli along the apical surfaces of their epithelia and that the WT symbionts appear more closely associated with these microvilli (Fig. S6). These observations are consistent with earlier work showing that the host epithelial cells swell in response to WT symbionts, a response that does not occur with colonization by Δ*lux* symbionts (42). We also observed less vesicular material surrounding these dark-mutant symbionts (Fig. S6, bottom), suggesting that the production of outer membrane vesicles (OMVs) by Δ*lux V. fischeri* is relatively less than that of WT. In addition, in a comparison of OMV proteins derived from culture-grown WT and Δ*lux* cells, the mutant OMVs had 25% fewer proteins than those of the WT, that is, 80 of the 323 identified in the WT strain were not detected in the OMVs of the dark mutant (Table S5). Taken together, these data suggest that the effect of light production may be indirect; *i.e*., the lack of luminescence, as well as the defect in cell swelling and a reduced proteome, may preclude normal interaction of the Δ*lux* symbionts and their OMVs with host cells.

### NanoSIMS Analysis Reveals Abnormal Phenotypes of the Dark Mutant

To determine whether the trafficking of biochemical products from the symbiont was compromised in the Δ*lux* strain, we built upon previous NanoSIMS work demonstrating that ^15^N-labeled material produced by uniformly labeled symbiont cells was transmitted into the light-organ epithelia (43). In this prior study, exposure to either stable-isotope labeled WT symbiont cells or their isolated OMVs resulted in the highest concentration of symbiont products in the nuclei (primarily in the nucleoli) of the epithelia. Here, we asked whether this signature of imported molecules was detected in Δ*lux*-colonized light organs. A NanoSIMS analysis comparing light organs colonized by either ^15^N-labeled WT or Δ*lux* symbionts revealed that crypt epithelial cells imported less ^15^N product during colonization by the Δ*lux* mutant, and that the nuclei of the epithelium surrounding the mutant population were significantly less labeled (Fig. 4).

**Fig. 4.**
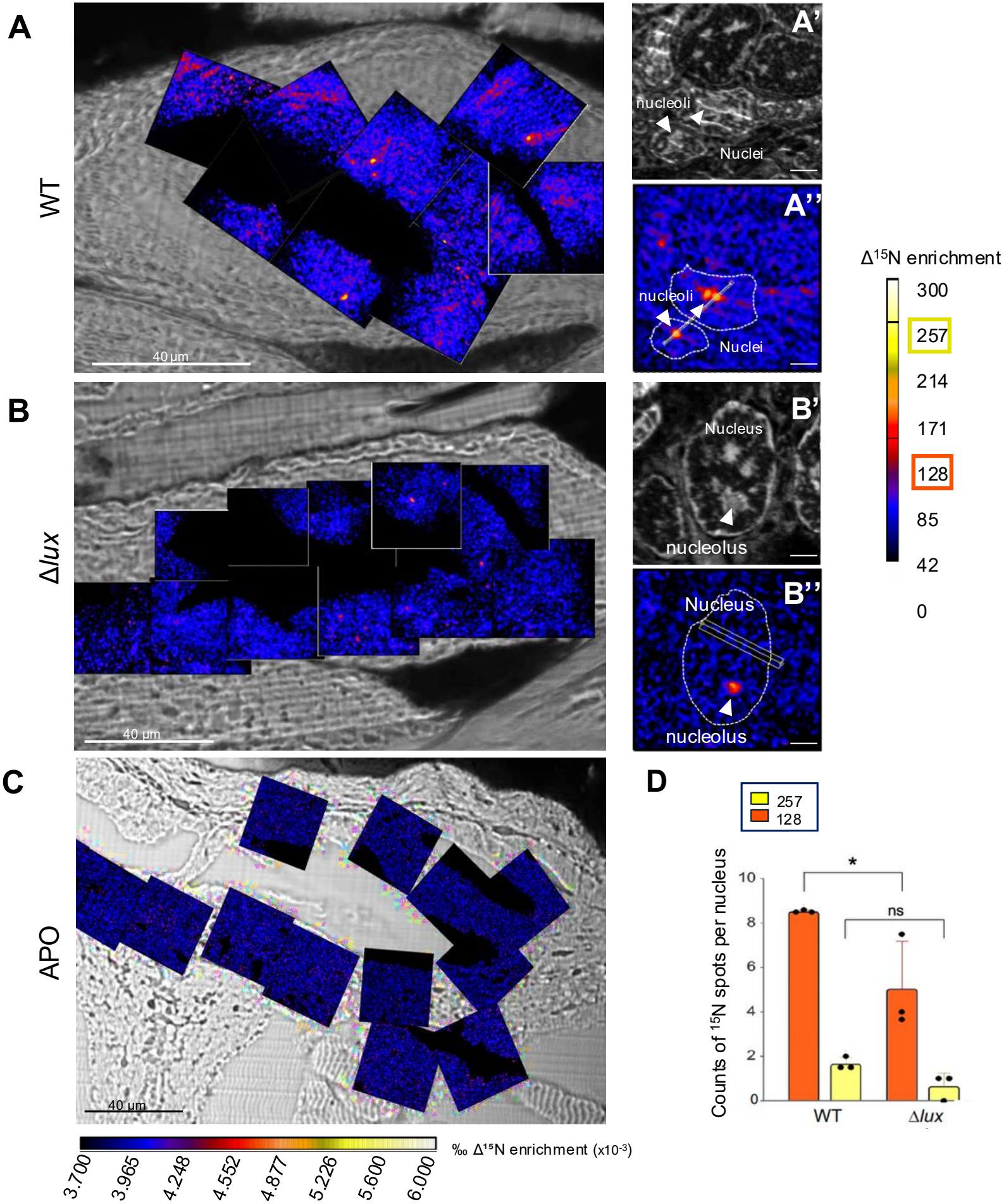
NanoSIMS analyses revealed that *Δlux* is defective in the transport of bacterial products into host tissues. (*A*, *B*, *C*) ^15^N enrichment in crypts of light organ in WT, *Δlux* and APO animals. Newly hatched animals were exposed for 3-h to either ^15^N-labeled WT or *Δlux V. fischeri* cells; to assess levels of ^15^N in the tissues, a nonsymbiotic control exposed to ^15^N was included (n = 3 animals for each condition). Animals were then fixed, embedded and sectioned (see Materials and Methods for details). Crypts of the light organ were located and analyzed for ^15^N enrichment and mosaics were created of cell layers around the crypt spaces. ^15^N enriched spots (size distribution: 1-3 µm) were identified and counted by eyes after processed NanoSIMS ratio images using L’IMAGE software package after background reduction (binning 5–7 pixels, smoothing width 13, and thresholding based on a standard ratio of 0.003663 with a ratio range of 0.0037–0.006, see Supplemental Methods for details). (*A’*, *A’’*, *B’*, *B’’*) High magnification of nuclei of WT and *Δlux* exposed animals showing nucleoli enrichment, scale bar = 2 µm. Dotted outlines represent the nuclei, and section lines drawn across panels A’’ and B’’ were used to measure the 15N enrichment in the euchromatin. (*D*) Quantification of nuclear spots at two levels of enrichment (red, low; yellow, high) for WT and *Δlux* conditions. For the two conditions, each of the three data points represents a biological replicate, i.e., a single animal’s light organ. Comparisons between multiple groups were analyzed using two-way ANOVA with Tukey multiple comparisons test. ns: not significant, P > 0.05; *P ≤ 0.05; **P ≤ 0.01; ***P ≤ 0.001.

Because recent studies have shown that OMVs produced by the symbionts are the source of specific bacterial signals that are transferred into host cells (44, 45), we next asked whether the normal nuclear trafficking of EsGal1 protein into animals colonized by WT *V. fischeri* (Fig. 3*A*) could be induced by exposing uncolonized juveniles to either WT or Δ*lux* OMVs. Treatment with OMVs isolated from WT cells grown in culture resulted in the appearance of EsGal1 protein in the nuclei of the crypt epithelium (Fig. 5*A, A’*), demonstrating that the nuclear retention of EsGal1 could be signaled by OMVs alone. In contrast, and consistent with colonized light organs (Fig. 3*A*), persistent nuclear localization of EsGal1 was also compromised during exposure to Δ*lux*-derived OMVs. Specifically, ICC analysis demonstrated that animals exposed to OMVs from the Δ*lux* strain translocated much less galaxin protein to the epithelial nuclei of the light-organ crypts (Fig. 5*B, B’*), providing evidence that dark mutants are defective in their communication with host cells. Because Δ*lux* OMVs presented at the same concentration as WT OMVs were deficient in maintaining galaxin in host nuclei, we conclude that (i) symbiont cells and/or their bioluminescence are not necessary for this response, and (ii) a deficiency in the makeup of Δ*lux* OMVs, not their concentration, underlie their defect in galaxin localization (Figs. 4 and 5). Colonization by a strain missing the *lux* operon results in both a reduction of galaxin in the nucleus (Fig. 3 *A, B*) and a diminished change in host gene expression (40), a relationship that is consistent with the notion that galaxin’s nuclear presence underlies much of the normal transcriptional response driven by wild-type symbionts.

**Fig. 5.**
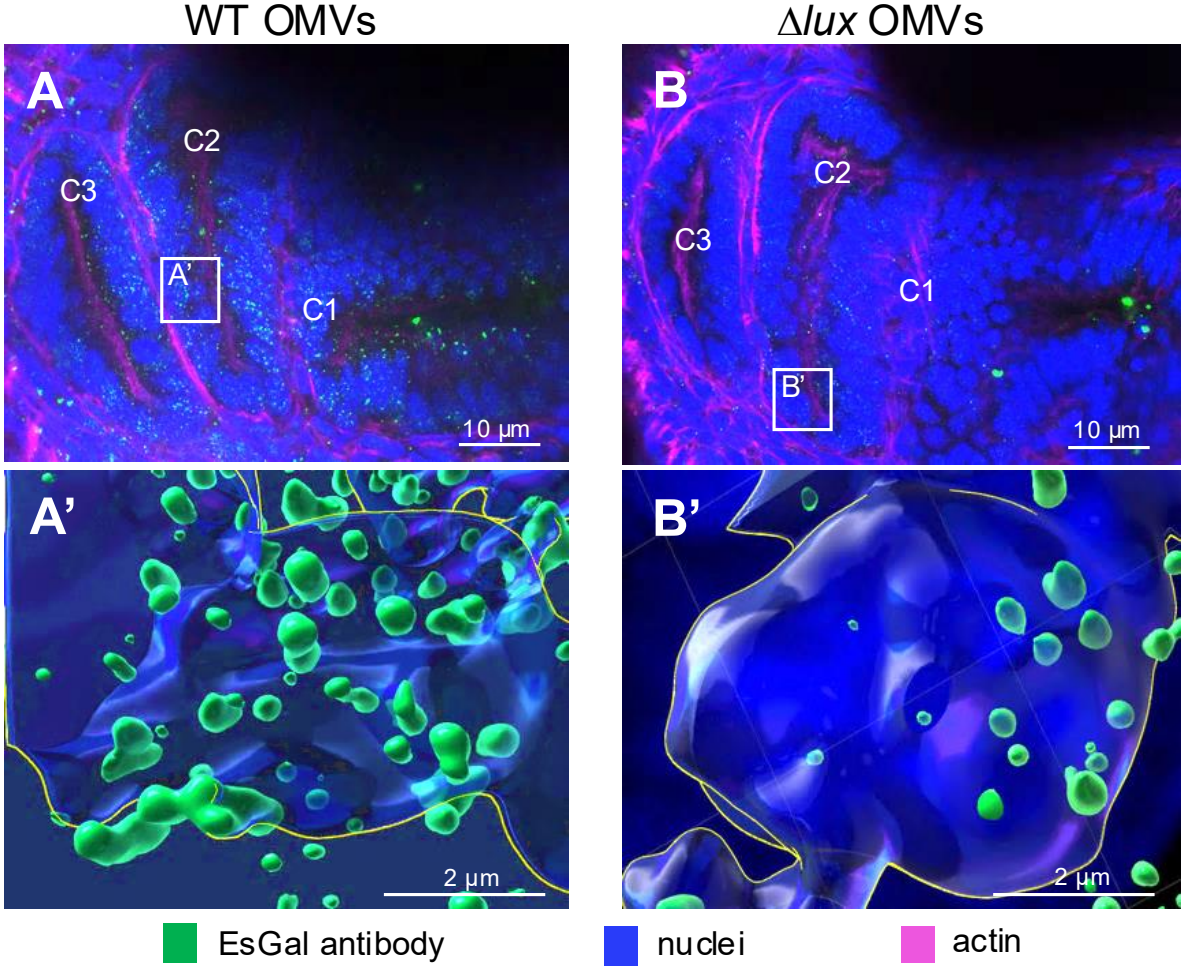
Confocal EsGal1 ICC images illustrating that OMVs isolated from WT and Δ*lux V. fischeri* cells associate with the crypt nuclei similarly to the patterns of exposure to live cells of these two conditions. Low magnification images of crypts: (*A*) exposed to WT OMVs; (*B*) exposed to Δ*lux* OMVs; white boxes, regions at higher magnification in (*A’,B’*). (*A’,B’*) Representative Imaris renderings of nuclei of crypt cells exposed to WT and Δ*lux* OMVs demonstrating the difference in abundance of EsGal1 labelling between the two conditions.

## Discussion

Embryogenesis is a period during which organ systems begin to develop and interact with one another, a process that continues through ontogeny. The exception to this pattern occurs in an environmentally transmitted host microbiome (46), which is acquired anew each generation post-embryonically, and is, by any definition, a true ‘organ system’. The development of the microbiome across ontogeny only begins at birth or hatching; nevertheless, our data provide evidence that late-stage embryogenesis prepares the animal for a healthy host-microbe initial encounter and subsequent development. We found that an anticipatory induction of AMP production in embryonic tissues that will interact with the microbiome is likely an evolutionarily conserved feature, as it occurs in the two distantly related species examined here, a mollusk and a mammal. This conservation should not be surprising, as interactions with the microbial world have been driving developmental patterns since the beginnings of animal evolution (47).

The strong upregulation of AMPs in the last days of embryogenesis had not been previously reported. The data here suggest that, should the last period of embryogenesis be cut short, as occurs in preterm birth, normal development of the microbiome organ system will be compromised. Numerous studies are available showing that a major challenge for preterm infants is the onset of necrotizing enterocolitis (NEC), which correlates strongly with an aberrant microbiome [for reviews, see (48–50)]. This dysbiosis is characterized by a less diverse bacterial assemblage, with fewer beneficial microbes and more pathogens. These characteristics are accompanied by a loss of barrier function of the gut epithelia and inflammation of the tissues.

EsGal1, the focus of deeper analyses in this study, belong to a family of proteins that share archetypal domains with cysteine-rich, tandem repeats, often with di-cysteine motifs that enable a beta-hairpin structure (Fig. S7). Galaxin was first described in 2003 in corals, where it is considered to promote the formation of the coral skeleton (51). In the last 20+ years, galaxin-like repeat domains have been identified in proteins of animals in at least 10 phyla, including both invertebrate and vertebrate species, and in protists and a methanotrophic bacterium – all life forms in the domain Archaea [(52); Fig. S7]. The functions of the proteins with galaxin-like domains may be quite varied, as previously suggested (30, 53). For example, and relevant here, antimicrobial behavior of a galaxin has been reported in another mollusk species, the mussel *Mytilus galloprovincialis,* in its response to an infection by the pathogen, *Vibrio splendidus* (54). In *E. scolopes*, galaxins occur in high concentrations in two symbiotic organs, the light organ and the accessory nidamental gland, which is a female specific organ that harbors bacteria incorporated into the egg capsules for protection against fouling by fungi (55).

All four EsGal proteins expressed in the light organ are cationic; EsGal1, on which we focused here, has a predicted isoelectric point (pI) of 9.7 (30). In the embryos, it was first detected by ICC in the cytoplasm at mid-stage embryogenesis and then, in later stages, in both the cytoplasm and nucleus of the crypt epithelia. Once the lumina of the crypts had expanded during post-hatch colonization by *V. fischeri*, the protein localized to three areas, cytoplasm, nucleus, and crypt spaces, as had been previously reported (30). Other than galaxin, of the rich array of *E. scolopes* AMPS, the only other reported in the light-organ crypt nuclei is Bactericidal Permability Increasing Protein 2 [BPI2; (56)].

The nuclear/cytoplasmic/extracellular occurrence of AMPs has been previously reported for other antimicrobials. For example, both HMGB1 (57) and HMGB2 (58) (High-Mobility-Group Box1/2) as well as histones [for review, see (59)] occur in these three regions. All these proteins are cysteine-rich and have pIs between 9 and 11, which not only facilitates their function as DNA-binding modulators of gene expression in the nucleus, but also their roles as extracellular AMPs in the gut, where they structure the microbiome and inhibit microbial pathogenesis [see, *e.g*., (60, 61)]. These proteins and the squid EsGal1 might be considered as ‘moonlighting’ (for review, see (62)], *i.e*., having multiple, noncanonical functions, depending on the context.

In the squid host, EsGal1 in the crypt spaces occurs within a rich array of other antimicrobials (Fig. 1*E*), which have been the subject of several studies [for review, see (17)]. Together these AMPs likely shape the functioning of the symbiont population. The function of nuclear galaxin may be associated with modulating the effect of bacterial OMV cargo that enters the nucleus. Early studies of the system by NanoSIMS studies (43, 63) in which *V. fischeri* cells were ^15^N labeled showed that the cargo of their labeled OMVs enters host light-organ crypt epithelia. The cargo contains hundreds of proteins and a wide variety of nucleic acids. NanoSIMS detected the most robust ^15^N labeling in the nuclei of the crypt epithelial cells, where the symbiont-derived proteins may be acting as nucleomodulins (64). Such bacterial proteins/peptides translocate to the nuclei of host animals andmodulate responses of their cells. They have been principally studied in pathogens, notably in opportunistic pathogens in the gut [for review, see (63)]. While the nature of the interactions of EsGal1 with the symbiont OMV molecules that enter the nucleus remains to be determined, the basic pI of EsGal1 suggests a possible involvement in the control of gene expression in response to the OMV cargo.

The galaxins exhibited different responses at the transcriptional and protein-localization levels. This phenomenon is not unusual, as transcript and encoded protein turnover can vary dramatically. For example, in the embryos, as mentioned, the transcript is undetectable in mid-embryogenesis, while protein can be visualized by ICC. These data suggest that the protein is not turning over in the cells but rather is rather stable and accumulating. In addition, the differential responses of mRNA and protein may represent distinct regulatory processes. Although EsGal1 transcripts were most highly represented in Δ*lux*-colonized animals, EsGal1 protein showed reduced nuclear localization under the same conditions. Thus, the strong transcriptional response to Δ*lux* does not necessarily translate into increased nuclear accumulation of EsGal1. The elevated galaxin expression in the Δ*lux*-colonized animals may reflect a compensatory host response to the impaired symbiotic state, although this transcriptional response does not appear sufficient to restore normal EsGal1 nuclear localization. This distinction may reflect the fact that bacterial recognition can induce galaxin transcription independently of luminescence, whereal luminescence and other symbiont-derived signals may contribute to the subsequent cellular processing, localization, or maintenance of EsGal1.

The broader phenotypic differences observed following Δ*lux* colonization further support the possibility that multiple symbiont-derived signals contribute to the normal host response. Here we showed that the Δ*lux* mutant was not only defective in light production, but also differs from WT in: (i) its relationship with host crypt microvilli (TEM; Fig S4); (ii) the protein cargo of its OMVs (proteomic analysis, Table S5) and abundance and distribution of bacterial-derived material within host cells (NanoSIMS; Fig. 4).Together with the reduced nuclear localization of EsGal1, these observations suggest that Δ*lux* fails to establish the same downstream host cellular state as WT symbionts. In this context, the previously reported lack of induction of an importin-family gene in Δ*lux*-colonized animals (65) is particularly relevant, as importins regulate the nuclear entry of cytoplasmic proteins. Although our data do not establish a direct transport defect for EsGal1, the combination of altered OMV cargo, reduced uptake of bacterial-derived materia, and reduced nuclear EsGal1 localization raises the possibility that symbiont-derived signals contribute to the cellular processes that maintain EsGal1 in the host nucleus.

Light production is the principal currency that the symbionts provide to the night-active host as a camouflaging mechanism. As such, it is ecologically but not physiologically obligate. Earlier studies have shown that the light organ form and function reflect this phenomenon. Light as the major driver of symbiont-induced changes in gene expression and the organ expresses the genes required for light perception (40). Our data refine this model by suggesting that luminescence is not required for galaxin transcription itself, as EsGal1 expression was highest in Δ*lux* colonized animals. Rather, luminescence and other symbiont-derived signals may contribute to the subsequent cellular localization and maintenance of EsGal1. Thus, galaxin may contribute to, rather than independently drive, the host response to symbiosis (Fig. S1*B*).

Taken together, our data suggest that late embryonic AMP production is an important feature of the establishment of normal host-microbiome interactions in post embryogenesis. Different AMPs appear to respond differently to symbiont-associated signals, suggesting that they may act in concert while fulfilling distinct functions during host-symbiont accommodation. Determining the individual functions of these AMPs, and how bacterial signals regulate their transcription, localization and activity will require future functional studies. These fiindings provide exciting avenues for future research on the features of host-symbiont partnership in environmentally acquired symbiotic systems.

## Materials and Methods

### Animal collection and care

See Supplemental Materials for information

### Extraction of Embryonic RNA

For each RNA-seq biological replicate, all samples were collected from the same clutch as previously described (1). Five embryos were used per replicate and three replicates per stage were sampled. After as much of the seawater as possible was removed, 50 μl of TRIzol® Reagent (Life Technologies, Carlsbad, CA) was added and embryos were flash frozen in liquid nitrogen and kept at -80 °C until library preparation.

### Genomic and Transcriptomic Analyses

Transcriptomic data from adult tissues is available at the Sequence Read Archive under the Bioproject (PRJNA907048). The reads were mapped with STAR aligner and counts were obtained with featureCounts tools from subread package against the annotated chromosomal reference genome. For chromatin conformation analysis and Hi-C maps for *E. scolopes,* we used the HiCPlotter biotool and the Hi-C data are deposited under the Bioproject PRJNA661684 (1).

### Gene Annotations

For genes annotations, we used the NCBI’s BLAST/ TBLASTN tool (66), the UniProt website (52) and the EggNOG Database (67).

### Data Visualization

The statistical analyzes and the production of the heatmap graphs were carried out using the RStudio 2021.09.2 Build 382 software © 2009-2022 RStudio, PBC, R version 4.2.1 (2022-06-23) and the pheatmap package (https://raivokolde.r-universe.dev/pheatmap/citation). Specific confocal microscope and imaging acquisition parameters are listed in Table S2. Fluorescence intensities were quantified using the Analyze Particles function on the Fiji software (68). NanoSIMS ion image processing was done with the L’IMAGE software (© 2008–2010, LNRS/CNRS, Lorraine, France). A bin size of 5-7 pixels was used to reduce the noise of the data. In each processed ratio image, we used a standard ratio of 0.003663, and a ratio range of 0.0037 -- 0.006.

### Quantification and Statistical Analysis

For the RNA data on embryological development, the samples were taken from 8 time points representing development stages 14 to 28, with 3 replicates for each time point. For the final figures, we used the average of the replicates. For RNA expression analysis in adult tissues, 4 biological replicates per organ were used. Tissue-specific expression in a given set of tissues was identified using cutoff transcripts per million (TPM) > 20. Such cutoffs were previously employed (69) and used for comparison across datasets to obtain the initial list of candidate genes. For the heatmaps, a Z-score normalization was performed on the normalized read counts across samples for each gene. Z-scores were computed on a gene-by-gene (row-by-row) basis by subtracting the mean and then dividing by the standard deviation.

### Immunocytochemistry (ICC) Protocol

Whole embryos and juveniles were processed as previously described (70), with modifications as provided in Supplemental Methods.

### Hybridization Chain Reaction RNA-FISH (HCR) Protocol

HCR methods were derived from previous studies of the system (69) but applied to whole embryos and juveniles rather than light organs only. In our modified protocol, after colonization, fixation, and dissection, samples were permeabilized either on ice through a graded methanol series or with 1% Triton-X-100 in mPBST, depending on the sample type (embryos or juveniles). Samples were then pre-hybridized and incubated with HCR probes overnight. Excess probes were removed by washing, followed by amplification with hairpins (Molecular Technologies, California Institute of Technology, Pasadena, CA). The nuclei of the samples were labeled with TO-PRO-3, washed, and mounted in Vectashield. For both detailed protocols, see Supplemental Methods.

### Extraction of Light-Organ Central-Core Nuclei

Twelve central cores were dissected from the light organs of six euthanized adult *Euprymna scolopes* to create two biological replicates (6 central cores and 3 animals per replicate). To isolate intact nuclei, the central cores were homogenized in 300 µl of homogenization buffer [320 mM sucrose, 5 mM CaCl_2_, 3 mM magnesium acetate, 10 mM Tris pH 7.5, 0.1 mM EDTA pH 8, 0.1% IGEPAL (Sigma-Aldrich), 0.5X protease inhibitor, and 1 mM DTT, all in UltraPure water] on ice. For further details of the nuclear extraction, see Supplemental Methods.

We used a modification of a nuclear-protein extraction method that was previously described (71). The resulting extracts from the two biological replicates were sent to the University of Connecticut Proteomics and Metabolomics facility (Storrs, CT) for proteome characterization via low-input mass spectrometry, and for analysis of the resulting data. For details, see Supplemental Methods.

### Stable Isotope Labeling and NanoSIMS Analysis

Samples for NanoSIMS were prepared as previously described (43). The analysis was performed on a CAMECA NanoSIMS 50L instrument in the Center for Microanalysis associated with the Division of Geological and Planetary Sciences at California Institute of Technology (72). Briefly, following hatching, juvenile *E. scolopes* were placed in filter-sterilized (0.2 µm pore-size) Instant Ocean (FSIO) (Aquarium Systems, Ohio, USA) containing either wild-type or Δ*lux* strains of *V. fischeri* ES114 that had been uniformly ^15^N labeled as previously described (43). Four or five animals were exposed to this inoculum (10^6^ cells/ml in FSIO) for 3 h to initiate colonization. The animals were prepared for embedding and then sectioned using a Reichert Ultramicrotome Jung Ultracut E prior to NanoSIMS analysis. The parameters for the NanoSIMS analysis are described in the Supplemental Methods.

### Outer Membrane Vesicle (OMV) Isolation

Cultures of wild-type and Δ*lux* mutant *V. fischeri* strains were grown for 12-16 h to stationary phase in LBS (73), a rich marine medium, at 28 °C. OMVs were then isolated and purified from the cell-free culture medium as previously described (45), with minor modifications. In brief, bacterial cells were removed by centrifugation at 8,000 × g at 4 °C, and the supernatant was passed through a 0.2 μm pore-sized filter. OMVs were then pelleted by ultracentrifugation at 173,000 × g for 4 h at 4 °C. This crude OMV fraction was further purified by sucrose density gradient centrifugation. The relative concentration of the final OMV preparation was determined by measuring total protein content using the Qubit Protein Assay Kit.

### Western Blot (WB) Analysis

Two-hundred light organs were dissected and processed for nuclei extraction and preparation for WB as previously described (74). For details see Supplemental Methods. After extraction of the nuclei, denatured proteins were run onto a NuPAGE 12% Bis-Tris gel. An SDS-PAGE companion gel was run simultaneously to show the complexity of the extracted proteins. After electrophoresis, proteins were transferred to a polyvinylidene fluoride (PVDF) membrane. After washes, the membrane was incubated at room temperature (RT) overnight with anti-EsGal1 primary antibody (1:250 in blocking solution). After washes, the membrane was incubated for 1 h at RT with the secondary antibody in a 1:6000 in blocking solution. Following the final wash, the membrane was incubated in the dark for 5 min with enhanced chemiluminescent substrate and then imaged to determine cross reactivity with the EsGal1 antibody.

### Statistical Analyses

All statistical analyses were conducted using BioRender data analysis platform, which uses R (version 4.5.1) for computational analyses (Toronto, Canada; BioRender.com). Statistical analyses between two groups were analyzed using unpaired student’s t-test. Comparisons between multiple groups were analyzed using two-way ANOVA with Tukey test. P-value were described as; ns: not significant, P > 0.05; *P ≤0.05; **P ≤ 0.01; ***P ≤ 0.001; ****P ≤ 0.0001.

## Acknowledgments

The authors thank members of the labs of M.M.-N., E.G.R., V.J.O., and O.S. for helpful suggestions on the research. We thank Professor Barbara Wold, California Institute of Technology (Caltech), for discussions concerning her laboratory’s publication on embryonic mouse single-cell transcriptomics. We thank Professor Spencer Nyholm, University of Connecticut, and Maia Everhart (Caltech) for constructive comments on the manuscript. We thank the Caltech Beckman Institute cryo-EM Facility for use of the Tecnai T12 electron microscope, which is supported by a grant from National Institute of Allergy and Infectious Diseases (NIAID) of the National Institutes of Health (NIH), grant1U54-AI170856 to Professor Pamela J. Bjorkman, Caltech. We thank Yunbin Guan, Caltech, for his help with NanoSIMS image acquisition and Dr. A. Artymowicz, Caltech, for help with statistical analyses.

This research was supported by funding from NIH NIAID R37-AI50661 to M.M.-N. and E.G.R., NIH General Medical Sciences R01-GM135254 to E.G.R. and M.M.-N., which supported the salaries of author V. Avila-Magana (postdoctoral scholar), author L. Rouressol (graduate student), and N. Ranieri (technician), the European Research Council (ERC) European Horizons Programme 945026 to O.S., and the Gordon and Betty Moore Foundation Symbiosis in Aquatic Systems Program GBMF12188 to V.J.O.

The content of this contribution is solely the responsibility of the authors and does not necessarily represent the official views of the National Institutes of Health.

## Author Contributions

<u>Lisa Rouressol</u> - conceptualization, formal analysis, investigation, methodology, validation, writing, review, editing; <u>Viridiana Avila-Magaña</u> – investigation, validation, writing, review, editing; <u>Yongzhao Guo</u> - investigation, validation, writing, review, editing; <u>Xiao-Meng Hu</u> - investigation, validation, writing, review, editing; <u>Nicolina G. Ranieri</u> - investigation, validation, review; <u>Mark S. Ladinsky</u> - methodology, writing, review, editing; <u>Stella Baldwin</u> - investigation, validation, writing, editing; <u>Victoria J. Orphan</u> – conceptualization, validation, editing; <u>Edward G. Ruby</u> – conceptualization, validation, writing, review, editing; <u>Oleg Simakov</u> - conceptualization, formal analysis, funding acquisition, project administration, resources, supervision, writing, review, editing; <u>Margaret McFall-Ngai</u> - conceptualization, validation, formal analysis, funding acquisition, project administration, resources, supervision, writing, review, editing.

## Data and Code Availability

- Code for heatmaps and Hi-C maps has been deposited in GitHub: https://github.com/Lisar42/Lisar42.git

- The embryonic transcriptome data and Hi-C datasets are deposited under Bioproject PRJNA661684, published in Schmidbaur et al., 2022 (1).

- Complete proteomes for Tables S4 and S5 can be found in Figshare. https://doi.org/10.6084/m9.figshare.31358935

## This PDF file includes

- Main text and main-text figures 1–5

