## Supplemental Information for "Antimicrobial proteins as indicators of embryonic preparation and accommodation for a lifelong animal-bacterial partnership"

PNAS

Margaret McFall-Ngai
Email: mcfallng@caltech.edu

Oleg Simakov
Email: oleg.simakov@univie.ac.at

**This PDF file includes:**

Supporting text

Figures S1 to S7

Table 1 to 5

References

### <u>Supplemental Methods</u>

#### Immunocytochemistry

Whole embryos and juveniles were colonized for 24 h post-hatching and fixed with 4% PFA (paraformaldehyde) in mPBS (PBS: 50 mM sodium phosphate with 0.1 M NaCl, pH 7.4 and mPBS: 50 mM sodium phosphate with 0.45 M NaCl, pH 7.4) overnight at 4°C on a rotator, then washed 3 x 15 min with mPBS. For the dissection after fixation, the jelly and the chorion around the eggs were removed from the embryos; for the hatchlings, the skin and the funnel were removed to expose the LO. After dissection, the samples were permeabilized with 500 μl of 1% Triton X-100/mPBS (mPBST) for 2 d, then blocked in 500 μl of mPBST with 0.5% BSA and 1% goat serum overnight (for 10 ml: 50 mg BSA, 1 ml 10% Triton/mPBS, 100 μl goat serum, 9 ml mPBS. Primary antibody or IgG/preimmune control (Fig. S2*B*) was added to the embryos and hatchlings: 1:250 anti-EsGal1 in 500 μl of blocking solution for 7 d at 4°C with gentle agitation. Embryos and juveniles were washed 4 x 1 h each with 500 μl of mPBST, then secondary antibody goat anti-rabbit conjugated to FITC at a dilution of 1:25 was added in 500 μl of blocking solution overnight at 4°C with gentle agitation. Embryos and juveniles were washed 5 x 5 min in 500 μl mPBST, then washed in 1 x 5 min in 500 μl of 5X SSCT (sodium chloride/sodium citrate-Tween; for 40 ml: 10 ml of 20 X SSC and 40 μl of 100% Tween 20, then brought to 40 ml with DEPC-treated water). These samples were then counterstained overnight with TO-PRO-3 (Thermo Fisher Scientific, Irwindale, CA) and rhodamine phalloidin (Phalloidin Conjugates, Biotium, Fremont, CA) in 500 μl of mPBST. Embryos and juveniles were washed 3 x 15 min in 500 μl mPBST and then mounted on glass depression-well slides. For mounting, embryos and hatchlings were added to one drop of Vectashield (Fisher Scientific, Hampton, NH) in the well.

#### Hybridization Chain Reaction *In Situ* Hybridization (HCR)

In the sample preparation stage, a 4% paraformaldehyde (PFA) solution was freshly prepared by diluting 16% PFA stock into 1X mPBS. The fixative was added to scintillation vials, and embryos were transferred into cold 4% PFA. Embryos samples were fixed 1 h at room temperature with gentle rotation (Juveniles and hatchlings were fixed overnight at 4 °C). For dissection we used the same techniques as described in the ICC protocol defined above, removing the skin to provide direct access the LO. For embryos, samples were then dehydrated on ice through a graded methanol series consisting of 25%, 50%, 75%, and 100% methanol in mPBST for 5 min each, followed by storage overnight at -20 °C in 100% methanol. The next day, embryos samples were rehydrated on ice through the reverse methanol series (75%, 50%, and 25% methanol in mPBST, 5 min each), washed 2 x 5 min in mPBST on ice, and permeabilized by treatment with proteinase K (0.5 µl ml in mPBST) for 7-10 min at room temperature. Embryos samples were then treated with glycine 1X (precooled on ice for 5 min), rinsed twice briefly with glycine, washed once for 5 min in mPBST on ice, and fixed in 4% PFA in mPBS for 20 min on ice. For juveniles, samples were only permeabilized in 1% Triton-X – 100 mPBST overnight at 4°C with agitation. The probe hybridization buffer was preheated to 37°C before use. After two additional 5 min washes in mPBST at room temperature, samples were pre-hybridized in 50% hybridization buffer in mPBST for 5 min at room temperature and then hybridized in hybridization buffer (300 µl per embryos samples – 500 µl for juveniles) for 1 h at 37°C. A solution for the HCR probe was prepared by adding 2-8 pmol of each probe mixture in 250 µl of probe hybridization buffer at 37°C (2 µl used for light-organs, 3 µl for embryos and up to 5 µl for juveniles). The samples were then incubated overnight at 37°C. The following day, excess probes were removed by washing 4 x 15 min with 1 ml of probe wash buffer preheated at 37°C, followed by 2 x 5 min wash with 5X SSCT at room temperature and 3 x 5 min mPBST at room temperature. The amplification buffer was then placed to room temperature to equilibrate. Samples were pre-amplified with 300 µl of amplification buffer for 30 min at room temperature. Fluorochrome-labeled DNA hairpins h1 and h2 were separately prepared by adding 2 µl of 3 µM hairpin stock to separate tubes. The hairpins were then heat-treated individually in a thermocycler at 95°C for 90 sec and then cooled to room temperature for 30 min. The hairpin solution was prepared by adding snap-cooled h1 and h2 hairpins to 250 µl of amplification buffer per sample at room temperature. The samples were incubated overnight at room temperature, covered with foil, and gently agitated. The following day, excess hairpins were removed by washing the samples with 1 ml of 5X SSCT at room temperature in the following sequence: 2 x 5 min, 2 x 30 min, and 1 x 5 min. Counterstaining with TO-PRO-3 (1:1000) in 5X SSCT was performed overnight at 4°C. The next day, embryos and hatchlings were washed 3 x 15 min in 5X SSCT at room temperature and were mounted with Vectashield, as described for the ICC protocol.

#### Determination of the Nuclear Proteome

##### *Isolation of nuclei*

The ‘central core’ tissues of the adult *E. scolopes* light organs, which comprise only the epithelium and connective tissues that support the symbiont population, were isolated from other light organ tissues. The central cores were manually ground in 5-6 slow strokes per min for 10 min using disposable pestles. After, an additional 200 µl of ice-cold homogenization buffer was added to gently titrate samples via pipetting with low retention tips. The homogenization buffer was prepared in nuclease-free water containing 320 mM sucrose, 5 mM $CaCl_2$, 3 mM magnesium acetate, 10 mM Tris-HCl (pH 7.5), 0.1 mM EDTA, 1 mM DTT (dithiothreitol), 0.1% IGEPAL CA-630 (octylphenoxypolyethoxyethanol; Sigma-Aldrich, St. Louis, MO), 0.5 protease inhibitor cocktail (Roche Complete, EDTA-free; 50X stock; Hoffmann-La Roche, Basel, Switzerland) and 1 U/µl RNase inhibitor (Promega Corp., Madison WI). Homogenates were then passed through 10-µm pluriStrainer filters (PluriSelect, Germany) to remove large debris while separating nuclei. The 10-µm filter was subsequently washed with an additional 500 µl homogenization buffer to maximize nuclei recovery. The resulting filtrates were centrifuged in a swinging bucket rotor at 500 x g for 5 min at 4 °C to pellet nuclei. The supernatant contained cytoplasmic material, so it was removed and stored separately. The resulting nuclear pellets were washed twice with a wash buffer (identical to the homogenization buffer but replacing the IGEPAL volume with UltraPure water), removing remaining detergent and cytoplasmic contaminants. To test the effectiveness of the washes, 1 µl of each wash was spotted onto filter paper and stained with Coomassie Brilliant Blue to see if residual proteins remained.

##### *Extraction of the nuclei of the adult light-organ central cores*

To begin nuclear protein extraction, each nuclear pellet was resuspended in 100 µl of RIPA buffer (Thermo Fisher Scientific, Waltham, MA) and 1 µl protease inhibitor. Each sample was centrifuged at 500 x g for 5 min at room temperature to remove insoluble debris. The resulting supernatant was transferred to a LoBind Eppendorf tube and sonicated on ice (a 30-sec pulse followed by a 30-sec cooling interval for 3 min) to lyse nuclei. The samples were then centrifuged at 17,000 x g for 20 min at 4 °C to further remove insoluble debris. The resulting supernatants contained soluble nuclear proteins that were stored at -20 °C.

##### *Nuclear proteomics*

At the University of Connecticut Proteomics and Metabolomics Facility, samples from the adult light-organ central-core nuclear extracts were supplemented with an SDS stock to a final concentration of 2% (v/v), reduced with DTT to break cysteine disulfide bonds, alkylated with iodoacetamide to prevent re-formation of disulfides, and digested with a mixture of trypsin and Lys-C proteases added at a 1:10 (w:w) enzyme-to-protein ratio. Peptides were desalted prior to mass spectrometry analysis. Approximately 300 ng of each sample was injected onto the timTOF HT instrument (Bruker Daltonics, Billerica, MA) using a 1-hour liquid chromatography gradient separation and data-independent acquisition (dia)-PASEF. By using Spectronaut (1) the proteomic raw data were first filtered by using a list of common contaminant proteins. The downstream identification of the nuclear proteins was done using a translated *E. scolopes* transcriptomic database (2). Five possible modifications per peptide were allowed, including methionine oxidation, protein N-terminal acetylation, deamidation (N/Q), and glutamine conversion to pyroglutamate. Resulting protein abundance values were $\log_2$ transformed to normalize intensity distributions, allowing for comparison of relative protein abundance. Relative protein abundances were ranked from high to low based on their $\log_2$-transformed abundance values.

#### Preparation for NanoSIMS Analysis

Wild-type and Δ*lux* strains of *V. fischeri* ES114 were grown overnight on LBS agar plates. One colony of bacterial cells was then transferred to a minimal salts medium (5), which was supplemented with 11 mM of $^{15}N$-ammonium chloride (NH4Cl; 99% $^{15}N$; Cambridge Isotope Laboratories, Inc., MA, USA), 40 mM of glycerol, 50 mM of PIPES buffer (pH 7.2), and 5 g/l−1 of Celtone base powder (98% $^{15}N$; Cambridge Isotope Laboratories, Inc.). Cultures of 100 ml were grown shaking at 28 °C. Levels of $^{15}N$ enrichment were maximized by a serial subculturing of the bacteria into fresh labelled media (initial OD600nm = 0.0025, i.e., 30-40 generations). Cells from the last passage (OD600nm = 0.2-0.5) were thoroughly washed twice in filtered seawater (0.2-μm pore-sized Millipore membrane, Thermo Fisher Scientific, Irwindale, CA) by centrifugation (2 min, 8,000 rpm) immediately before inoculating seawater containing juvenile squid with ~104 cells/ml. After a 3-h exposure to either WT or Δ*lux* $^{15}N$-labeled bacteria, animals were fixed in 4% PFA at room temperature for 12 h; rinsed samples were then dehydrated in an ethanol series (30%, 50%, 60%, 70%, 80%, 90%, 95%, and 100%). The resultant samples were infiltrated with a 1:1 mixture of ethanol: unaccelerated Spurr’s resin for 2 h followed by a 1:9 mixture of ethanol: unaccelerated Spurr’s resin for 48 h before transfer to fresh, unaccelerated Spurr’s resin for one week. During each step of this fixation-infiltration procedure, samples were incubated on a rotator at room temperature. These animals were then embedded in 100% accelerated Spurr at 60 °C for 48 h. Following embedding, semithin sections (~1 μm) were cut using a Reichert Ultramicrotome Jung Ultracut E (Reichert-Jung, Vienna, Austria). Sections were placed in a drop of water on a 10-sample microscope slide (Polysciences, Warrington, PA), then placed on a 56 °C heating block to dry. The sections were screened with a Zeiss LSM 980 confocal (Zeiss Corp, Dublin, CA) using the brightfield channel, then cut with a diamond pen and sputter coated with gold on a Cressington 208HR instrument (Cressington Scientific Instruments, Watford Herts, UK) before NanoSIMS analysis.

NanoSIMS ion image processing was performed using the L’IMAGE software (© 2008–2010, LRSN/CNRS, Lorraine, France) (6). A bin size of 5–7 pixels was applied to reduce image noise. For each processed ratio image, a standard ratio of 0.003663, a ratio range of 0.003663 --

0.006, and a smoothing width of 13 were used. Crypt epithelial regions of interest (ROIs) were selected using sections previously screened with a Zeiss LSM 980 confocal microscope together with processed NanoSIMS raw $^{14}N\ ^{12}C\ -$ and $^{15}N\ ^{12}C\ -$ ion images (raster size = 34.989 microns) as reference (6). Within each ROI, $^{15}N$-labeled spots were identified by eye and manually counted following image processing in L’IMAGE software. Each crypt was imaged for 12 h or using overnight mosaic acquisition (dwell time settings resulted in acquisition times of 30 min to 1 h per plane, depending on the size of the raster and on the total image frames collected) to cover the entire crypt and the first layer of surrounding epithelial cells, around 9 to 12 planes collected per crypt. NanoSIMS analysis was performed using a Cameca NanoSIMS 50 L at the Caltech Microanalysis Center. Samples were pre-sputtered with a ~500 pA primary Cs+ ion beam of +8 keV (aperture diaphragm D1 = 1) until the $^{12}C^{15}N-$ ion reaching a steady state. Negative secondary ion images of $^{12}C-$, $^{14}N^{12}C-$, $^{15}N^{12}C-$, $^{31}P-$, $^{32}S-$ and secondary electronic image were then simultaneously collected with a lower (~7 pA, D1=2) primary beam current across areas of 35 x 35 μm. Mass calibration was done for $^{12}C-$, $^{14}N^{12}C-$,$^{31}P-$ and $^{32}S-$ after each frame and $^{14}N^{12}C-$ was the reference peak for $^{15}N^{12}C-$.

#### Preparation for NanoSIMS Analysis

Wild-type and Δ*lux* strains of *V. fischeri* ES114 were grown overnight on LBS agar plates. One colony of bacterial cells was then transferred to a minimal salts medium (5), which was supplemented with 11 mM of $^{15}N$-ammonium chloride ($NH_4Cl$; 99% $^{15}N$; Cambridge Isotope Laboratories, Inc., MA, USA), 40 mM of glycerol, 50 mM of PIPES buffer (pH 7.2), and 5 $g/l^{-1}$ of Celtone base powder (98% $^{15}N$; Cambridge Isotope Laboratories, Inc.). Cultures of 100 ml were grown shaking at 28 $^{o}C$. Levels of $^{15}N$ enrichment were maximized by a serial subculturing of the bacteria into fresh labelled media (initial $OD_{600nm}$ = 0.0025, *i.e.*, 30-40 generations). Cells from the last passage ($OD_{600nm}$ = 0.2-0.5) were thoroughly washed twice in filtered seawater (0.2-μm pore-sized Millipore membrane, Thermo Fisher Scientific, Irwindale, CA) by centrifugation (2 min, 8,000 rpm) immediately before inoculating seawater containing juvenile squid with ~$10^4$ cells/ml. After a 3-h exposure to either WT or Δ*lux* $^{15}N$-labeled bacteria, animals were fixed in 4% PFA at room temperature for 12 h; rinsed samples were then dehydrated in an ethanol series (30%, 50%, 60%, 70%, 80%, 90%, 95%, and 100%). The resultant samples were infiltrated with a 1:1 mixture of ethanol: unaccelerated Spurr’s resin for 2 h followed by a 1:9 mixture of ethanol: unaccelerated Spurr’s resin for 48 h before transfer to fresh, unaccelerated Spurr’s resin for one week. During each step of this fixation-infiltration procedure, samples were incubated on a rotator at room temperature. These animals were then embedded in 100% accelerated Spurr at 60 °C for 48 h. Following embedding, semithin sections (~1 μm) were cut using a Reichert Ultramicrotome Jung Ultracut E (Reichert-Jung, Vienna, Austria). Sections were placed in a drop of water on a 10-sample microscope slide (Polysciences, Warrington, PA), then placed on a 56 °C heating block to dry. The sections were screened with a Zeiss LSM 980 confocal (Zeiss Corp, Dublin, CA) using the brightfield channel, then cut with a diamond pen and sputter coated with gold on a Cressington 208HR instrument (Cressington Scientific Instruments, Watford Herts, UK) before NanoSIMS analysis.

NanoSIMS ion image processing was performed using the L’IMAGE software (© 2008–2010, LRSN/CNRS, Lorraine, France) (6). A bin size of 5–7 pixels was applied to reduce image noise. For each processed ratio image, a standard ratio of 0.003663, a ratio range of 0.0037 -- 0.006, and a smoothing width of 13 were used. Crypt epithelial regions of interest (ROIs) were selected using sections previously screened with a Zeiss LSM 980 confocal microscope together with processed NanoSIMS raw $^{14}N^{12}C-$ and $^{15}N^{12}C-$ ion images (raster size = 34.989 microns) as reference (6). Within each ROI, $^{15}N$-labeled spots were identified by eye and manually counted following image processing in L’IMAGE software. Each crypt was imaged for 12 h or using overnight mosaic acquisition (dwell time settings resulted in acquisition times of 30 min to 1 h per plane, depending on the size of the raster) to cover the entire crypt and the first layer of surrounding epithelial cells, around 9 to 12 planes collected per crypt.

#### Sample Preparation for Electron Microscopy

Light organs were excised and transferred immediately to a 4°C prefixative solution of 3% glutaraldehyde, 1% paraformaldehyde, 5% sucrose in mPBS. Whole light organs were rinsed with fresh mPBS containing 10% Ficoll, placed into brass planchettes (Ted Pella, Inc., Redding, CA), and rapidly frozen with a Wohlwend Compact-03 high-pressure freezing machine (Technotrade International, Inc., Mancester, NH). The frozen samples were transferred under liquid nitrogen to cryotubes (Nunc, Thermo Fisher Scientific, Irwindale, CA) containing a frozen solution of 2.5% osmium tetroxide, 0.05% uranyl acetate in acetone. Tubes were loaded into an AFS-2 freeze-substitution machine (Leica Microsystems, Vienna, Austria) and processed at -90°C for 72 h, warmed over 12 h to -20°C, held at that temperature for 6 h, then warmed to 4°C for 2 h. The fixative was removed, and the samples rinsed 3x with cold acetone, after which they were infiltrated with Epon-Araldite resin (Electron Microscopy Sciences, Morgantown, PA) over 48 h. Tissue pieces were then flat-embedded between Teflon-coated glass microscope slides and the resin polymerized at 60°C for 48 h.

#### Electron Microscopy and Dual-Axis Tomography.

Embedded tissues were observed by light microscopy and appropriate regions were extracted with a microsurgical scalpel and glued to the tips of plastic sectioning stubs. Semi-thin (170 nm) serial sections were cut with a UC6 ultramicrotome (Leica Microsystems, Vienna, austria) using a diamond knife (Diatome Ltd., Nidau, Switzerland). Sections were placed on Formvar-coated, copper-rhodium slot grids (Electron Microscopy Sciences, Morgantown, PA) and stained with 3% uranyl acetate and lead citrate. For some experiments, gold beads (10 nm) were placed on both surfaces of the grid to serve as fiducial markers for subsequent image alignment. Grids were placed in a dual-axis tomography holder (Model 2040, E.A. Fischione Instruments, Export, PA) and imaged with a Tecnai T12-G2 transmission electron microscope operating at 120 KeV (Thermo Fisher Scientific, Hillsboro, OR) equipped with a 2k x 2k CCD camera (XP1000; Gatan, Inc., Pleasanton, CA). Tomographic tilt-series and large-area montaged overviews were acquired automatically using the SerialEM software package (3). For tomography, samples were tilted ±62° and images collected at 1° intervals. The grid was then rotated 90° and a similar series taken about the orthogonal axis. Tomographic data was calculated, analyzed, and modeled using the IMOD software package (4, 5, 6) on iMac Pro and Mac Studio M1 and M3 computers (Apple, Inc., Cupertino, CA).

#### Western Blot

For sample preparation, 10 µl of protein lysate were mixed with 7.5 µl LDS sample buffer (Invitrogen™ NuPAGE™ LDS Sample Buffer (4X), Thermo Fisher Scientific, Invitrogen, Irwindale, CA), 3 µl dithiothreitol (DTT), and 9.5 µl nuclease-free water. Samples were heated at 70°C for 10 min prior to electrophoresis. Denatured proteins were loaded onto a NuPAGE 12% Bis-Tris gel, and gels were run halfway through the resolving phase at 175 V using MES SDS running buffer (Thermo Fisher, Invitrogen, Irwindale, CA); 50 ml diluted to 1 liter with distilled water to optimize separation of the 15 kDa EsGal1 protein. A prestained molecular weight ladder (PageRuler™ Prestained Protein Ladder, 10-180 kDa) was included on each gel. To determine the complexity of the proteins in the extract, a companion gel was run simultaneously, fixed for 15 min in 40% ethanol and 10% acetic acid, and stained overnight with colloidal Coomassie (Bio-Rad, Hercules, CA). After electrophoresis, proteins were transferred to a polyvinylidene luoride (PVDF) membrane (Bio-Rad Trans-Blot Turbo Transfer Pack, 0.2 µm PVDF, Hercules, CA) using the Bio-Rad Trans-Blot Turbo system over a 7 min period. The PVDF membrane was placed overnight at 4°C in blocking solution (5% milk in TBST). The 500 ml solution of TBST consisted of 100 ml 1 M Tris-HCl pH 7.5, 150 ml 5 M NaCl, and 5 ml Tween-20, brought to volume with distilled water. After three washes (3 × 5 min) in TBST, the membrane was incubated at room temperature overnight with anti-EsGal1 primary antibody (1:250; 120 µl antibody in 30 ml blocking solution) with gentle rocking. Following three additional TBST washes (3 × 5 min), the membrane was incubated for 1 h at room temperature with the secondary antibody, HRP-conjugated goat anti-rabbit IgG (Jackson ImmunoResearch, West Baltimore Pike, West Grove, PA) diluted 1:6000 (6 µl in 30 ml blocking solution). After three final washes (3 × 10 min), the membrane was incubated in the dark for 5 min with enhanced chemiluminescent substrate (SuperSignal™ West Pico Plus, kit, Thermo Fisher Scientific, Irwindale, CA) prepared at a 1:1 ratio. Signal was detected using an Azure Biosystems 400 imaging system (Azure Biosystems, Inc., Dublin, CA) under chemiluminescence mode with automated acquisition settings. Fig. S2*A*.

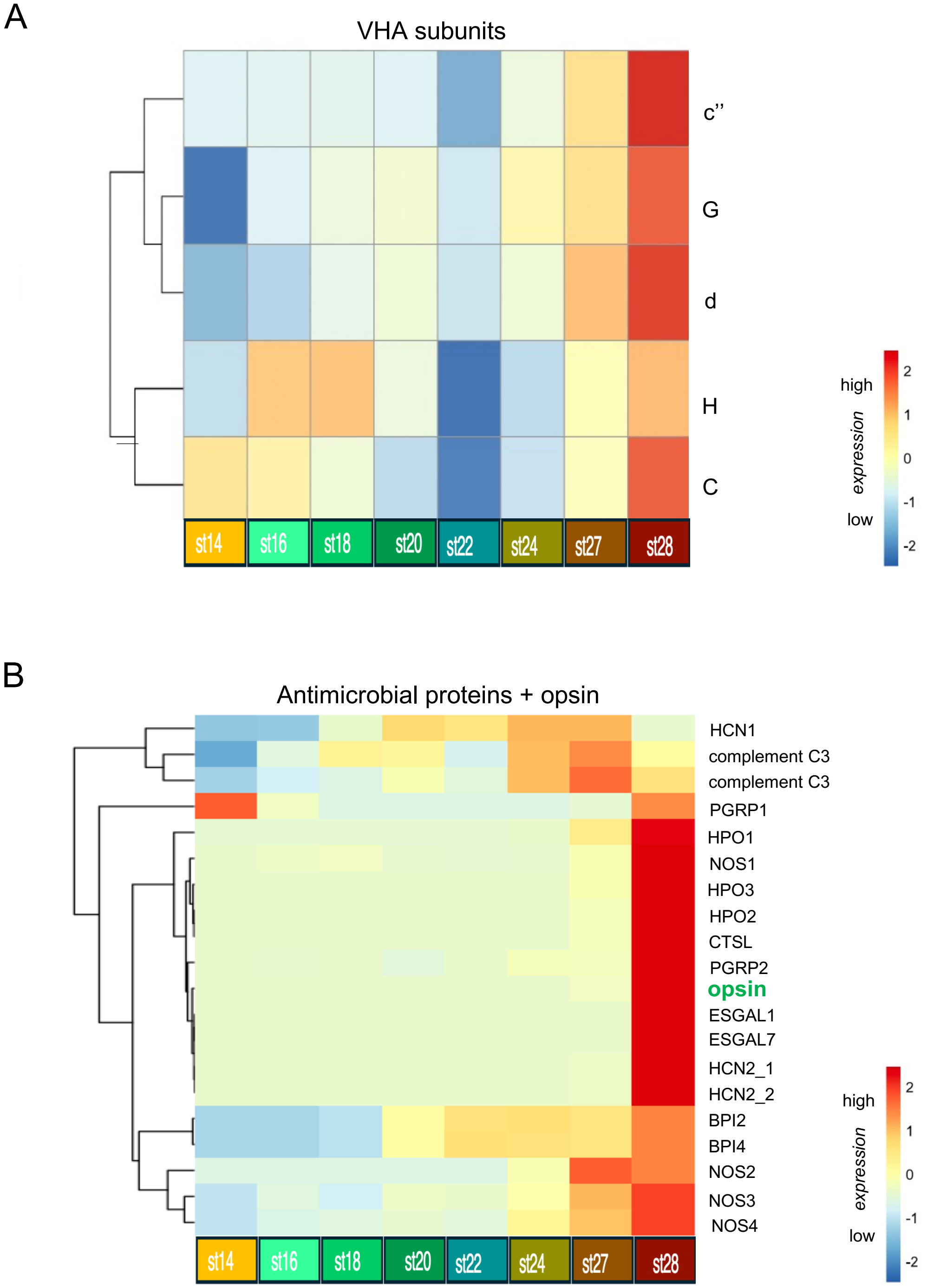

**Fig. *S*1.** Other genes of whole embryos, upregulated during late embryogenesis, that encode proteins associated with squid symbiont recognition and accommodation. (*A)* A heatmap of the subunit genes of the proton pump, VH-ATPase (VHA). (*B*) A heatmap of genes encoding antimicrobial proteins (derived from Fig. 1C) with the addition of opsin (green). While not an antimicrobial, opsin has been included to show that the gene that encodes opsin is also upregulated at the end of embryogenesis. BPI, bacteriocidal-permeability-increasing protein; CTSL, cathepsin L; ESGAL, galaxin; HCN, hemocyanin; HPO, halide peroxidase; LBP, lipopolysaccharide-binding protein; NOS, nitric oxide synthase; PGRP, peptidoglycan-recognition protein.

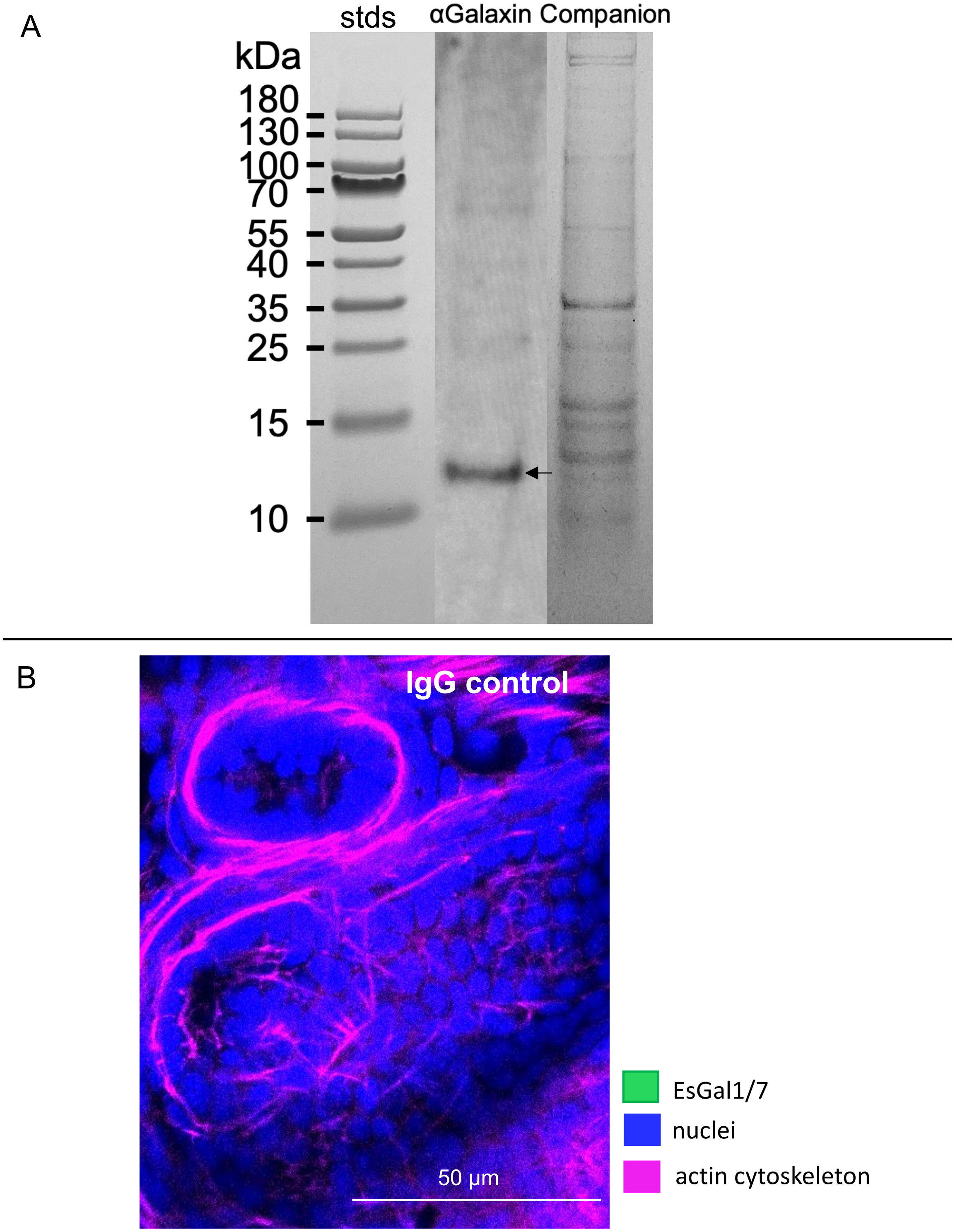

**Fig. S2.** Controls for EsGal1 antibody use in immunocytochemistry. (*A*) A western blot of the lysate of juvenile light-organ nuclei probed with the EsGal1 antibody. The companion gel (right) showed the complexity of the proteins in the lysate. In the transblotted lane for the western blot (middle), the antibody cross reacted strongly with a single protein species (arrow) at the molecular weight of EsGal1. For both the lanes of the companion gel and western were loaded with the same protein concentrations. (*B*) An IgG control for EsGal1 ICC. For each time-point or condition of ICC (e.g., Fig. 2), an IgG control was used with the same amount of rabbit IgG protein, as was used with the IgG purified antibody. The IgG controlled showed little to no background in all cases.

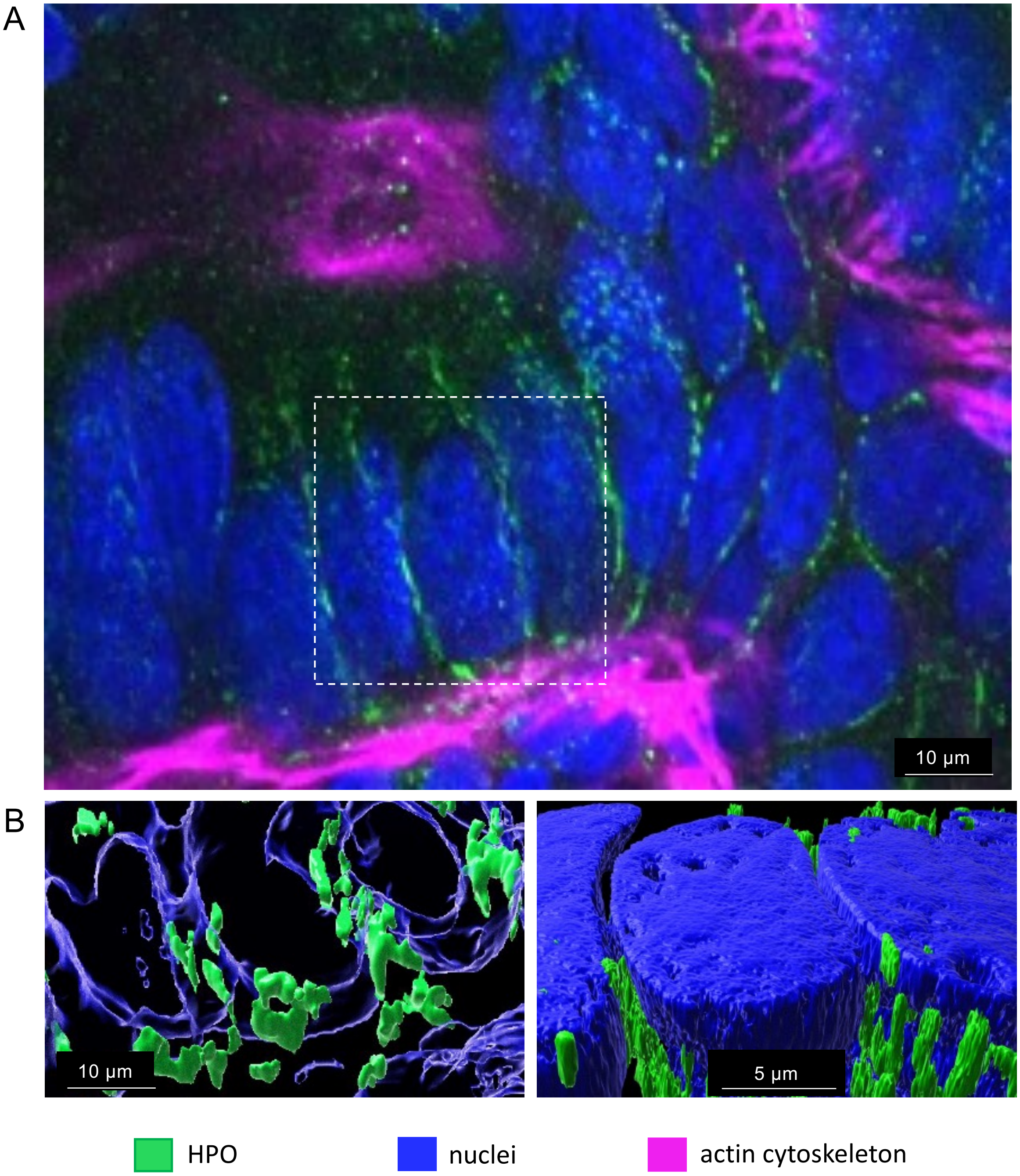

**Fig. S3.** HPO labeling detected principally in the light-organ crypt-cell cytoplasm. *(A)* Confocal micrograph of immunocytochemistry of a light-organ crypt showing the location of cross reactivity with the halide peroxidase (HPO) antibody. *(B)* Imaris renderings of higher magnification of the region in dash-lined box in (A); left, image with transparency; right, image without transparency, showing that the principal labeling of the HPO antibody occurred in regions adjacent to, but not inside, the nucleus.

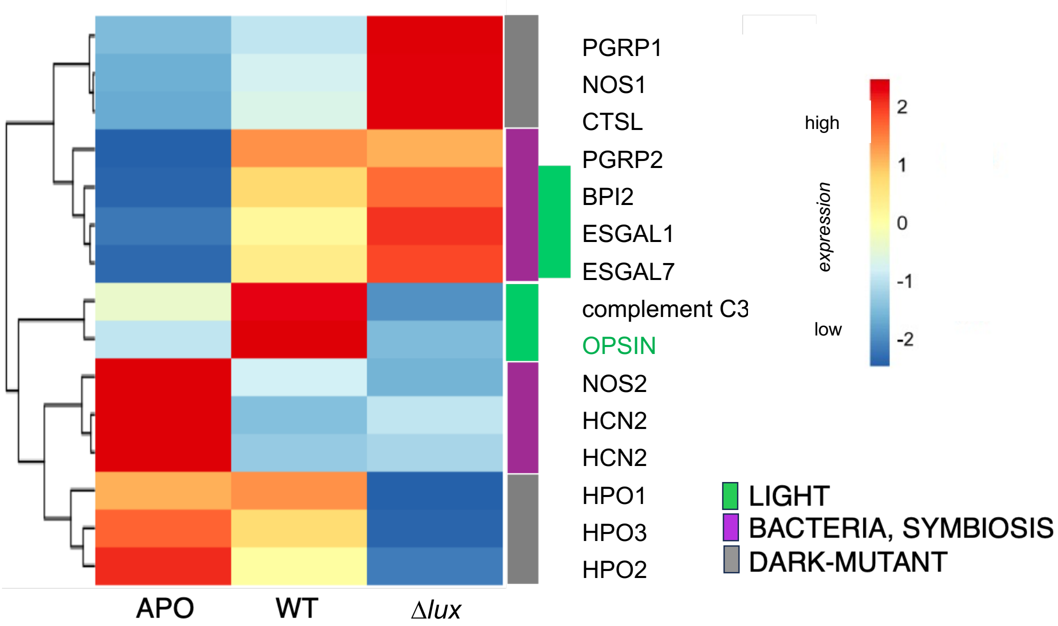

**Fig. S4.** A heat map showing the patterns of opsin and antimicrobial-protein gene expression of the light organ in juvenile animals at 24 h post hatch under three colonization conditions : (i) aposymbiotic, in natural seawater without *V. fischeri* cells present; (ii) with wild-type strain ES114 cells added to natural seawater; and (iii) with the cells of the mutant Δ*lux* strain added to the natural seawater. BPI, bacteriocidal permeability-increasing protein; CTSL, cathepsin L; ESGAL, galaxin; HCN, hemocyanin; HPO, halide peroxidase; NOS, nitric oxide synthase; PGRP, peptidoglycan-recognition protein.

A

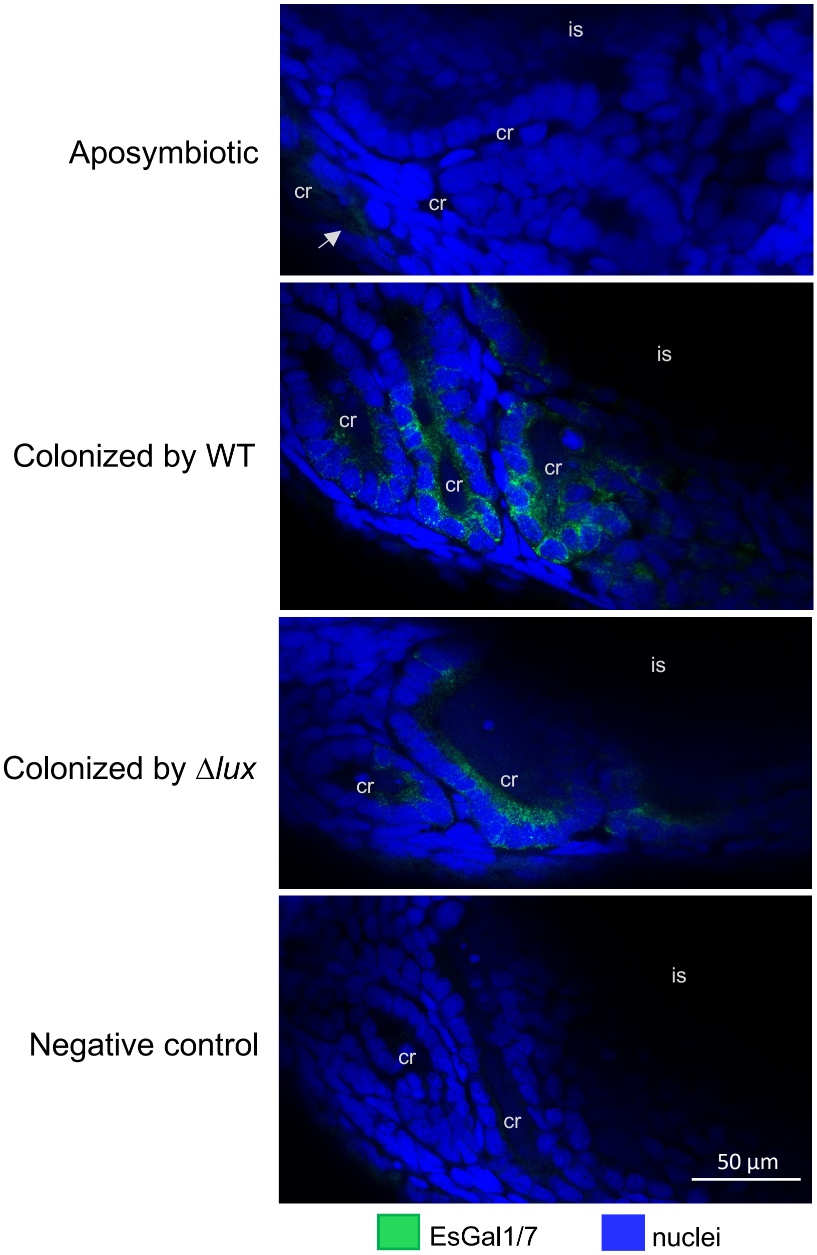

B

HCR Probes

1 - atacgtcgacgtgactgtggaaatcggacgtacgacccacagttccaaatct

2- tgttctggaaaagtaaggacaagaatcggaagctataccaagtgctgtagaa

3- attgcatacgatcatagaactcgtatctgttgttctggcgttgtaaaaagaa

4- gctttgtgttgtgctggccgtgttaccatgaaaccaactaagcggtcagcat

5- atgatgaaaatcgctaccctgttgtgtgtcatgtttggtttgttagctaggc

6- cccggaataaatacagggagatgttgcagatataatgtatacaattcgcaat

**Fig. S5.** HCR of EsGal1 at 24 h post hatch. (*A*) Upper, Confocal images - Very faint signal was seen in the aposymbiotic light organs (upper image, arrow), whereas both WT-colonized (upper middle) and Δ*lux*-colonized (lower middle) animals had abundant HCR signal. No detectable signal was seen in the WT-colonized negative control (lower image). cr, crypt region; is, ink sac; n = 5 for each condition. (*B*) HCR probes used for this experiment.

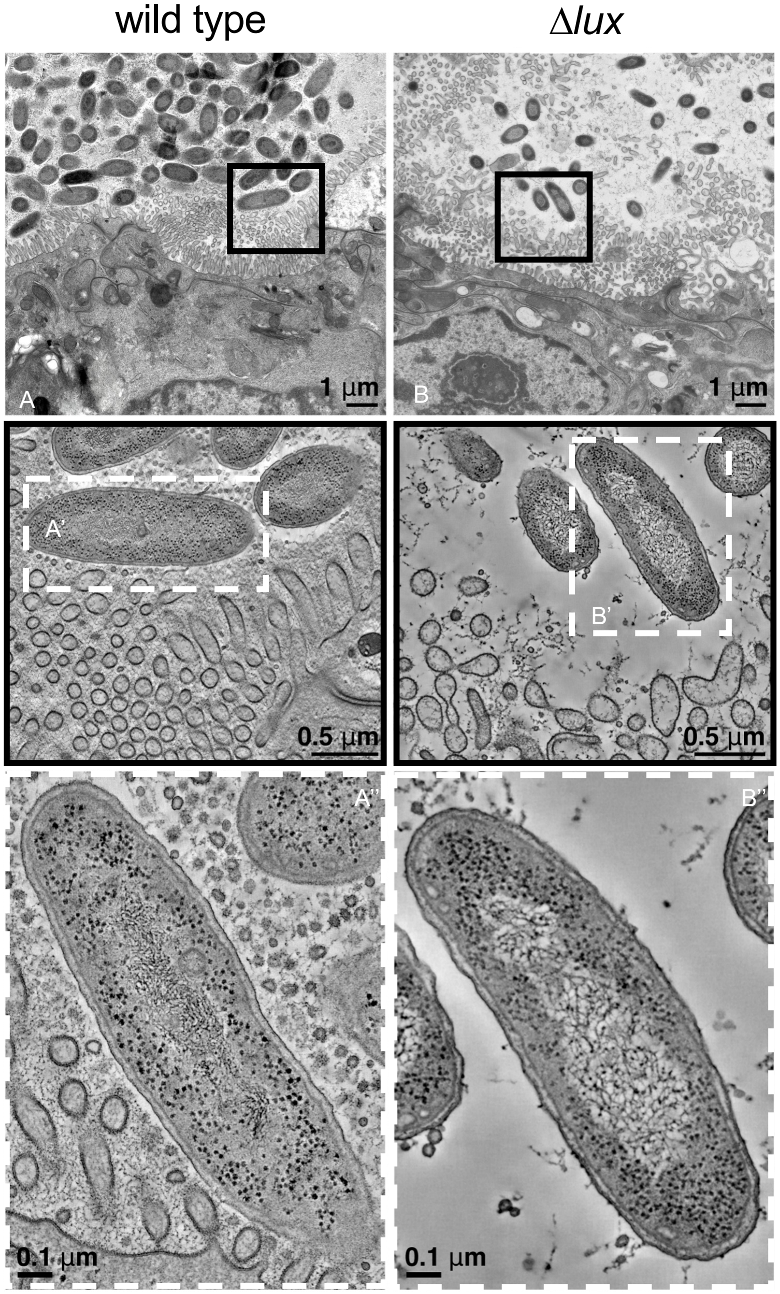

**Fig. S6.** TEMs of *V. fischeri* ES114 wild-type parent and a Δ*lux* mutant at low (top), medium (middle), and high (bottom) magnifications showing the relationship of these symbionts to the apical surfaces of the crypt epithelial cells. Top panels are montaged projections of TEM images and middle and bottom panels are electron tomographic (ET) slices.

### EsGal1

*Signal sequence*:
*Residues 1-16*
MMKIATLLCVMFGLLA

*Chain sequence*:
*Residues 17-129*
RRIRRRDCGNRTYDPQFQICCSGKVRTRIGSYTKCCRTIAYDHRTRICCSGVVKRKPGIN
TGRCCRYNVYNSQYALCCAGRVTMKPTKRSACCKYRAYDTDNFRCFKGKILPK

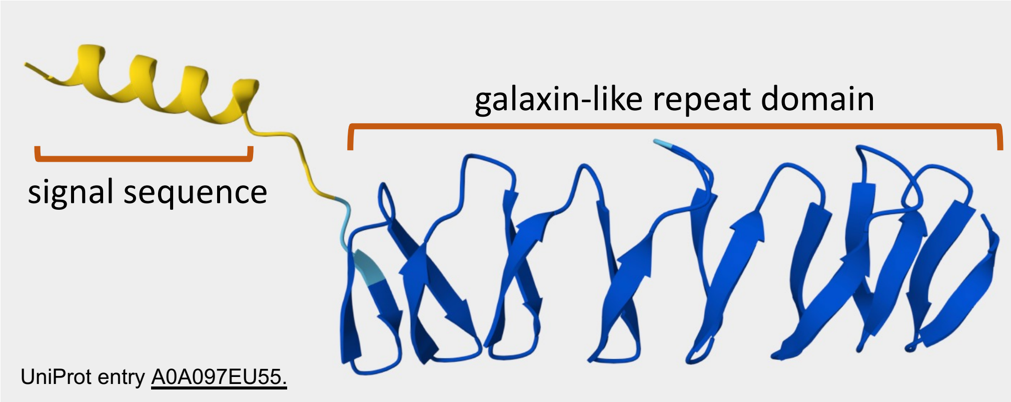

**Model Confidence:**

Very high (pLDDT > 90)
Confident (90 > pLDDT > 70)
Low (70 > pLDDT > 50)
Very low (pLDDT < 50)

**AlphaFold produces a per-residue confidence score (pLDDT) between 0 and 100. Some regions with low pLDDT may be unstructured in isolation.**

#### *Methanospirillum hungatei* (190 aa)

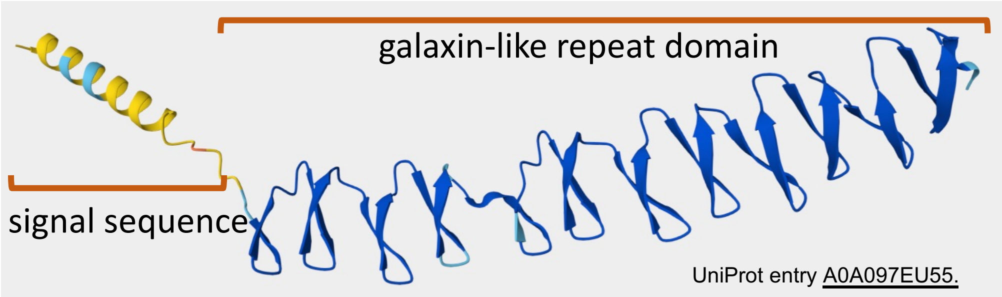

**Fig. S7**. The sequence and structure of an EsGal1 (top image) and, to illustrate the domain-structure conservation, a *Methanospirillum hungatei* protein; UniProt Consortium 2025.

**Table S1.** Gene name abbreviations

**Fig. 1*C***

| Abbreviations | Gene name |
| --- | --- |
| Complement C3 | Complement component 3 |
| PGRP4 | Peptidoglycan recognition protein 4 |
| PGRP1 | Peptidoglycan recognition protein 1 |
| LBP1 | Lipopolysaccharide Binding Protein 1 |
| NOS | Nitric oxide synthase |
| HPO | Halide peroxidase |
| CTSL | cathepsin L |
| PGRP2 | Peptidoglycan recognition protein 2 |
| OPN | Osteopontin |
| ESGAL1 | Galaxin 1 |
| HMCN2 | Hemicentin 2 |
| BPI | Bactericidal Permeability Increasing Protein |
| LBP3 | Lipopolysaccharide Binding Protein 3 |
| BPI2/4 | Bactericidal Permeability Increasing Protein 2/4 |

**Fig. 1*D***

| Abbreviations | Gene name |
| --- | --- |
| TLR2 | Toll-like receptor 2 |
| TLR3 | Toll-like receptor 3 |
| TLR13 | Toll-like receptor 13 |
| ATP6V0A4 | ATPase H+ Transporting V0 Subunit A4 |
| TLR4 | Toll-like receptor 4 |
| TLR8 | Toll-like receptor 8 |
| BPIFB5 | BPI fold containing family B, member 5 |
| S100A8 | S100 calcium-binding protein A8 |
| S100A9 | S100 calcium-binding protein A9 |
| LBP | Lipopolysaccharide binding protein |
| REGIII$\gamma$ | Regenerating islet-derived protein III-$\gamma$ |
| TLR7 | Toll-like receptor 7 |
| ATP6V0A1 | ATPase $H^+$ Transporting V0 Subunit A1 |
| CAMP | Human Cathelicidin Antimicrobial Peptide |
| LTF | Lactotransferrin |
| C3 | Complement component 3 |
| BPIFB1 | BPI Fold Containing Family B Member 1 |
| TLR12 | Toll-like receptor 12 |
| DEFA43 | Defensin Alpha 43 |
| MPO | Myeloperoxidase |
| DEFA24 | Defensin Alpha 24 |
| DEFB37 | Defensin beta 37 |
| REG3B | Reg3b regenerating islet-derived 3 beta |
| CTSL | cathepsin L |
| LITAF | Lipopolysaccharide Induced TNF Factor |
| TLR1 | Toll-like receptor 1 |
| DEFA3 | Defensin Alpha 3 |
| PGLYRP1 | Peptidoglycan recognition protein 1 |
| DEFA17 | Defensin Alpha 17 |
| ATP6V0A2 | ATPase H+ Transporting V0 Subunit A2 |
| TCIRG1 | T cell immune regulator 1 |

**Fig. 1*E***

| Abbreviations | Gene name |
| --- | --- |
| GADPH | Glyceraldehyde-3-phosphate dehydrogenase |
| TERT | Telomerase reverse transcriptase |
| PAH | Phenylalanine hydroxylase |
| TKR86C | Tachykinin-like peptides receptor 86C |
| GYG1 | Glycogenin 1 |
| UNG2 | Uracil-DNA glycosylase |
| MPO | Myeloperoxidase |
| CTRC | Chymotrypsin C |
| SLC16A12 | Solute carrier family 16 member 12 |
| ESGAL | Galaxin |
| SULT1B1 | Sulfotransferase family 1B member 1 |
| POX | Protoporphyrinogen oxidase |
| HPO | Halide peroxidase |
| TDCB | L-threonine dehydratase catabolic |
| CRYM | Crystallin Mu |
| TG | Thyroglobulin |
| GPX | Glutathione Peroxidase 1 |
| AGL | Amylo-alpha-1,6-glucosidase And 4-alpha-glucanotransferase |
| TNNI | Troponin I |
| GAL3ST1 | Galactose-3-O-sulfotransferase 1 |
| CORIN | Corin, serine peptidase |
| TYRP1 | Tyrosinase-related protein 1 |

**Table S2.** Imagining characteristics

| Figure | Instrument, upright/inverted | Location | Objective | Detector type | Dyes, Excitation/Emission, laser used |
| --- | --- | --- | --- | --- | --- |
| 2A-St19/10d-ICC | Zeiss LSM 800 inverted | Caltech, Pasadena, CA | Plan-Apochromatic 40x/1.30 Oil DIC (UV) VIS-IR M27 | GaAs-PMT | TO-PRO-3 (642/661 nm), Alexa Fluor 488 (490/525 nm), Rhodamine phalloidin (540/565 nm) |
| 2A-St21/12d-ICC | Zeiss LSM 800 inverted | Caltech, Pasadena, CA | Plan-Apochromatic 40x/1.30 Oil DIC (UV) VIS-IR M27 | GaAs-PMT | TO-PRO-3 (642/661 nm), Alexa Fluor 488 (490/525 nm), Rhodamine phalloidin (540/565 nm) |
| 2A-St22/13d-ICC | Zeiss LSM 800 inverted | Caltech, Pasadena, CA | Plan-Apochromatic 40x/1.30 Oil DIC (UV) VIS-IR M27 | GaAs-PMT | TO-PRO-3 (642/661 nm), Alexa Fluor 488 (490/525 nm), Rhodamine phalloidin (540/565 nm) |
| 2B-St26/17d-HCR | Zeiss LSM 900 upright | Caltech, Pasadena, CA | Plan-Apochromatic 40x/1.30 Oil DIC (UV) VIS-IR M27 | GaAs-PMT | TO-PRO-3 (642/661 nm), Alexa Fluor 488 (493/517 nm) |
| 2B-St28/19d-HCR | Zeiss LSM 800 inverted | Caltech, Pasadena, CA | Plan-Apochromatic 40x/1.30 Oil DIC (UV) VIS-IR M27 | GaAs-PMT | TO-PRO-3 (642/661 nm), Alexa Fluor 488 (493/517 nm) |
| 2B-St30/21d-HCR | Zeiss LSM 800 inverted | Caltech, Pasadena, CA | Plan-Apochromatic 40x/1.30 Oil DIC (UV) VIS-IR M27 | GaAs-PMT | TO-PRO-3 (642/661 nm), Alexa Fluor 488 (493/517 nm) |
| 2B-St26/17d-ICC | Zeiss LSM 800 inverted | Caltech, Pasadena, CA | Plan-Apochromatic 40x/1.30 Oil DIC (UV) VIS-IR M27 | GaAs-PMT | TO-PRO-3 (642/661 nm), Alexa Fluor 488 (490/525 nm), Rhodamine phalloidin (540/565 nm) |
| 2B-St28/19d-ICC | Zeiss LSM 980 inverted | Caltech, Pasadena, CA | Plan-Apochromatic 40x/1.30 Oil DIC (UV) VIS-IR M27 | GaAs-PMT | TO-PRO-3 (642/661 nm), Rhodamine phalloidin (540/565 nm), FITC (498/517 nm) |
| 2B-St30/21d-ICC | Zeiss LSM 900 upright | Caltech, Pasadena, CA | Plan-Apochromatic 40x/1.30 Oil DIC (UV) VIS-IR M27 | GaAs-PMT | TO-PRO-3 (642/661 nm), Rhodamine phalloidin (540/565 nm), FITC (498/517 nm) |
| 2C-left (processed) | Zeiss LSM 900 upright | Caltech, Pasadena, CA | Plan-Apochromat 63x/1.40 Oil DIC M27 | GaAs-PMT | TO-PRO-3 (642/661 nm), Rhodamine phalloidin (540/565 nm), FITC (498/517 nm) |
| 2C-right (processed) | Zeiss LSM 900 upright | Caltech, Pasadena, CA | Plan-Apochromat 63x/1.40 Oil DIC M27 | GaAs-PMT | TO-PRO-3 (642/661 nm), Rhodamine phalloidin (540/565 nm), FITC (498/517 nm) |
| 3A-APO-crypts-ICC | Zeiss LSM 900 upright | Caltech, Pasadena, CA | Plan-Apochromatic 40x/1.30 Oil DIC (UV) VIS-IR M27 | GaAs-PMT | TO-PRO-3 (642/661 nm), mRFP1.2 (590/612 nm), Rhodamine phalloidin (540/565 nm), FITC (498/517 nm) |
| 3A-WT-crypts-ICC | Zeiss LSM 900 upright | Caltech, Pasadena, CA | Plan-Apochromatic 40x/1.30 Oil DIC (UV) VIS-IR M27 | GaAs-PMT | TO-PRO-3 (642/661 nm), mRFP1.2 (590/612 nm), Rhodamine phalloidin (540/565 nm), FITC (498/517 nm) |
| 3A-Δ*lux*-crypts-ICC | Zeiss LSM 900 upright | Caltech, Pasadena, CA | Plan-Apochromatic 40x/1.30 Oil DIC (UV) VIS-IR M27 | GaAs-PMT | TO-PRO-3 (642/661 nm), mRFP1.2 (590/612 nm), Rhodamine phalloidin (540/565 nm), FITC (498/517 nm) |
| 3C-CFP-WT-monocolonized | Zeiss LSM 900 upright | Caltech, Pasadena, CA | Plan-Apochromatic 40x/1.30 Oil DIC (UV) VIS-IR M27 | GaAs-PMT | TO-PRO-3 (642/661 nm), mCherry (586/610 nm), Alexa Fluor 488 (490/525 nm), CFP (435/485 nm) |
| 3C-RFP-Δ*lux*-monoclonized | Zeiss LSM 900 upright | Caltech, Pasadena, CA | Plan-Apochromatic 40x/1.30 Oil DIC (UV) VIS-IR M27 | GaAs-PMT | TO-PRO-3 (642/661 nm), mCherry (586/610 nm), Alexa Fluor 488 (490/525 nm), CFP (435/485 nm) |
| 3C-CFP-WT-mono and co-colonized | Zeiss LSM 900 upright | Caltech, Pasadena, CA | Plan-Apochromatic 40x/1.30 Oil DIC (UV) VIS-IR M27 | GaAs-PMT | TO-PRO-3 (642/661 nm), mCherry (586/610 nm), Alexa Fluor 488 (490/525 nm), CFP (435/485 nm) |
| 3C-RFP-Δ*lux*-mono and co-colonized | Zeiss LSM 900 upright | Caltech, Pasadena, CA | Plan-Apochromatic 40x/1.30 Oil DIC (UV) VIS-IR M27 | GaAs-PMT | TO-PRO-3 (642/661 nm), mCherry (586/610 nm), Alexa Fluor 488 (490/525 nm), CFP (435/485 nm) |
| 3C'-Merge-colors-monocolonized | Zeiss LSM 900 upright | Caltech, Pasadena, CA | Plan-Apochromatic 40x/1.30 Oil DIC (UV) VIS-IR M27 | GaAs-PMT | TO-PRO-3 (642/661 nm), mCherry (586/610 nm), Alexa Fluor 488 (490/525 nm), CFP (435/485 nm) |
| 3C'-Merge-b&w-monocolonized | Zeiss LSM 900 upright | Caltech, Pasadena, CA | Plan-Apochromatic 40x/1.30 Oil DIC (UV) VIS-IR M27 | GaAs-PMT | TO-PRO-3 (642/661 nm), mCherry (586/610 nm), Alexa Fluor 488 (490/525 nm), CFP (435/485 nm) |
| 3C'-Merge-colors-mono and co-colonized | Zeiss LSM 900 upright | Caltech, Pasadena, CA | Plan-Apochromatic 40x/1.30 Oil DIC (UV) VIS-IR M27 | GaAs-PMT | TO-PRO-3 (642/661 nm), mCherry (586/610 nm), Alexa Fluor 488 (490/525 nm), CFP (435/485 nm) |
| 3C'-Merge-b&w-mono and co-colonized | Zeiss LSM 900 upright | Caltech, Pasadena, CA | Plan-Apochromatic 40x/1.30 Oil DIC (UV) VIS-IR M27 | GaAs-PMT | TO-PRO-3 (642/661 nm), mCherry (586/610 nm), Alexa Fluor 488 (490/525 nm), CFP (435/485 nm) |
| 5-OMVs-WT-ICC | Zeiss LSM 900 upright | Caltech, Pasadena, CA | Plan-Apochromatic 40x/1.30 Oil DIC (UV) VIS-IR M27 | GaAs-PMT | TO-PRO-3 (642/661 nm), Rhodamine phalloidin (540/565 nm), FITC (498/517 nm) |
| 5-IMARIS (processed) | Zeiss LSM 900 upright | Caltech, Pasadena, CA | Plan-Apochromatic 40x/1.30 Oil DIC (UV) VIS-IR M27 | GaAs-PMT | TO-PRO-3 (642/661 nm), Rhodamine phalloidin (540/565 nm), FITC (498/517 nm) |
| 5-OMVs-Δ*lux*-ICC | Zeiss LSM 900 upright | Caltech, Pasadena, CA | Plan-Apochromatic 40x/1.30 Oil DIC (UV) VIS-IR M27 | GaAs-PMT | TO-PRO-3 (642/661 nm), Rhodamine phalloidin (540/565 nm), FITC (498/517 nm) |
| 5-IMARIS (processed) | Zeiss LSM 900 upright | Caltech, Pasadena, CA | Plan-Apochromatic 40x/1.30 Oil DIC (UV) VIS-IR M27 | GaAs-PMT | TO-PRO-3 (642/661 nm), Rhodamine phalloidin (540/565 nm), FITC (498/517 nm) |
| Supp2-B-IgG-ICC | Zeiss LSM 800 inverted | Caltech, Pasadena, CA | Plan-Apochromatic 40x/1.30 Oil DIC (UV) VIS-IR M27 | GaAs-PMT | TO-PRO-3 (642/661 nm), Alexa Fluor 488 (490/525 nm), Rhodamine phalloidin (540/565 nm) |
| Supp3-HPO-ICC | Zeiss LSM 900 upright | Caltech, Pasadena, CA | Plan-Apochromat 63x/1.40 Oil DIC M27 | GaAs-PMT | TO-PRO-3 (642/661 nm), Rhodamine phalloidin (540/565 nm), FITC (498/517 nm) |
| Supp3-IMARIS (processed) | Zeiss LSM 900 upright | Caltech, Pasadena, CA | Plan-Apochromat 63x/1.40 Oil DIC M27 | GaAs-PMT | TO-PRO-3 (642/661 nm), Rhodamine phalloidin (540/565 nm), FITC (498/517 nm) |
| Supp6-Galaxin-negative-HCR | Zeiss LSM 800 upright | Caltech, Pasadena, CA | Plan-Apochromatic 40x/1.30 Oil DIC (UV) VIS-IR M27 | GaAs-PMT | TO-PRO-3 (642/661 nm), Alexa Fluor 488 (493/517 nm) |
| Supp6-Galaxin-*Δlux*-HCR | Zeiss LSM 800 upright | Caltech, Pasadena, CA | Plan-Apochromatic 40x/1.30 Oil DIC (UV) VIS-IR M28 | GaAs-PMT | TO-PRO-3 (642/661 nm), Alexa Fluor 488 (493/517 nm) |
| Supp6-Galaxin-APO-HCR | Zeiss LSM 800 upright | Caltech, Pasadena, CA | Plan-Apochromatic 40x/1.30 Oil DIC (UV) VIS-IR M29 | GaAs-PMT | TO-PRO-3 (642/661 nm), Alexa Fluor 488 (493/517 nm) |
| Supp6-Galaxin-WT-HCR | Zeiss LSM 800 upright | Caltech, Pasadena, CA | Plan-Apochromatic 40x/1.30 Oil DIC (UV) VIS-IR M30 | GaAs-PMT | TO-PRO-3 (642/661 nm), Alexa Fluor 488 (493/517 nm) |

**Table S2.** (continued) Imagining characteristics

| Figure | Track: laser wavelength, detection wavelength | Averaging, bit depth | Snap or Z-stack | Acquisition softwar | Image processing software |
|---|---|---|---|---|---|
| 2A-St19/10d-ICC | Track 1: (ToPr3) 640 nm, 0.05%, Track 2: (AF488) 488 nm, 0.045%, Track 3: (Rhoda) 561 nm, 0.05% | 4.16 | Snap | ZEN (blue edition) | FIJI (ImageJ) |
| 2-St21/12d-ICC | Track 1: (ToPr3) 640 nm, 0.05%, Track 2: (AF488) 488 nm, 0.045%, Track 3: (Rhoda) 561 nm, 0.05% | 4.16 | Snap | ZEN (blue edition) | FIJI (ImageJ) |
| 2A-St22/13d-ICC | Track 1: (ToPr3) 640 nm, 0.05%, Track 2: (AF488) 488 nm, 0.045%, Track 3: (Rhoda) 561 nm, 0.05% | 4.16 | Snap | ZEN (blue edition) | FIJI (ImageJ) |
| 2B-St26/17d-HCR | Track 1: (ToPr3) 640 nm, 0.05% Track 2: (AF488) 488 nm, 0.045% | 4.8 | Snap | ZEN (blue edition) | FIJI (ImageJ) |
| 2B-St28/19d-HCR | Track 1: (ToPr3) 640 nm, 0.05% Track 2: (AF488) 488 nm, 0.045% | 4.16 | Snap | ZEN (blue edition) | FIJI (ImageJ) |
| 2B-St30/21d-HCR | Track 1: (ToPr3) 640 nm, 0.05% Track 2: (AF488) 488 nm, 0.045% | 4.16 | Snap | ZEN (blue edition) | FIJI (ImageJ) |
| 2B-St26/17d-ICC | Track 1: (ToPr3) 640 nm, 0.05%, Track 2: (AF488) 488 nm, 0.045%, Track 3: (Rhoda) 561 nm, 0.05% | 4.16 | Snap | ZEN (blue edition) | FIJI (ImageJ) |
| 2B-St28/19d-ICC | Track 1: (ToPr3) 640 nm, 0.05% Track 2: (Rhoda) 561 nm, 0.05%, Track 3: (FITC) 488 nm, 0.045% | 4.8 | Snap | ZEN (blue edition) | FIJI (ImageJ) |
| 2B-St30/21d-ICC | Track 1: (ToPr3) 640 nm, 0.05% Track 2: (Rhoda) 561 nm, 0.05%, Track 3: (FITC) 488 nm, 0.045% | 4.16 | Snap | ZEN (blue edition) | FIJI (ImageJ) |
| 2C-left (processed) | Track 1: (ToPr3) 640 nm, 0.05% Track 2: (Rhoda) 561 nm, 0.05%, Track 3: (FITC) 488 nm, 0.045% | 4.16 | Z-stack, 0.5um steps | ZEN (blue edition) | Imaris v10.1 |
| 2C-right (processed) | Track 1: (ToPr3) 640 nm, 0.05% Track 2: (Rhoda) 561 nm, 0.05%, Track 3: (FITC) 488 nm, 0.045% | 4.16 | Z-stack, 0.5um steps | ZEN (blue edition) | Imaris v10.1 |
| 3A-APO-crypts-ICC | Track 1: (ToPr3) 640 nm, 0.05% Track 2: (mRF12) 561 nm, 0.05%, Track 3: (Rhoda) 488 nm, 0.045%, Track 4: (FITC) 488 nm, 0.045% | 4.8 | Snap | ZEN (blue edition) | FIJI (ImageJ) |
| 3A-WT-crypts-ICC | Track 1: (ToPr3) 640 nm, 0.05% Track 2: (mRF12) 561 nm, 0.05%, Track 3: (Rhoda) 488 nm, 0.045%, Track 4: (FITC) 488 nm, 0.045% | 4.8 | Snap | ZEN (blue edition) | FIJI (ImageJ) |
| 3A-Δ*lux*-crypts-ICC | Track 1: (ToPr3) 640 nm, 0.05% Track 2: (mRF12) 561 nm, 0.05%, Track 3: (Rhoda) 488 nm, 0.045%, Track 4: (FITC) 488 nm, 0.045% | 4.16 | Snap | ZEN (blue edition) | FIJI (ImageJ) |
| 3C-CFP-WT-monocolonized | Track 1: (ToPr3) 640 nm, 0.05% Track 2: (mCher) 640 nm, 0.05%, Track 3: (AF488) 488 nm, 0.045%, Track 4: (CFP) 405 nm, 0.035% | 4.8 | Snap | ZEN (blue edition) | FIJI (ImageJ) |
| 3C-RFP-Δ*lux*-monoclonized | Track 1: (ToPr3) 640 nm, 0.05% Track 2: (mCher) 640 nm, 0.05%, Track 3: (AF488) 488 nm, 0.045%, Track 4: (CFP) 405 nm, 0.035% | 4.8 | Snap | ZEN (blue edition) | FIJI (ImageJ) |
| 3C-CFP-WT-mono and co-colonized | Track 1: (ToPr3) 640 nm, 0.05% Track 2: (mCher) 640 nm, 0.05%, Track 3: (AF488) 488 nm, 0.045%, Track 4: (CFP) 405 nm, 0.035% | 4.8 | Snap | ZEN (blue edition) | FIJI (ImageJ) |
| 3C-RFP-Δ*lux*-mono and co-colonized | Track 1: (ToPr3) 640 nm, 0.05% Track 2: (mCher) 640 nm, 0.05%, Track 3: (AF488) 488 nm, 0.045%, Track 4: (CFP) 405 nm, 0.035% | 4.8 | Snap | ZEN (blue edition) | FIJI (ImageJ) |
| 3C'-Merge-colors-monocolonized | Track 1: (ToPr3) 640 nm, 0.05% Track 2: (mCher) 640 nm, 0.05%, Track 3: (AF488) 488 nm, 0.045%, Track 4: (CFP) 405 nm, 0.035% | 4.8 | Snap | ZEN (blue edition) | FIJI (ImageJ) |
| 3C'-Merge-b&w-monocolonized | Track 1: (ToPr3) 640 nm, 0.05% Track 2: (mCher) 640 nm, 0.05%, Track 3: (AF488) 488 nm, 0.045%, Track 4: (CFP) 405 nm, 0.035% | 4.8 | Snap | ZEN (blue edition) | FIJI (ImageJ) |
| 3C'-Merge-colors-mono and co-colonized | Track 1: (ToPr3) 640 nm, 0.05% Track 2: (mCher) 640 nm, 0.05%, Track 3: (AF488) 488 nm, 0.045%, Track 4: (CFP) 405 nm, 0.035% | 4.8 | Snap | ZEN (blue edition) | FIJI (ImageJ) |
| 3C'-Merge-b&w-mono and co-colonized | Track 1: (ToPr3) 640 nm, 0.05% Track 2: (mCher) 640 nm, 0.05%, Track 3: (AF488) 488 nm, 0.045%, Track 4: (CFP) 405 nm, 0.035% | 4.8 | Snap | ZEN (blue edition) | FIJI (ImageJ) |
| 5-OMVs-WT-ICC | Track 1: (ToPr3) 640 nm, 0.05% Track 2: (Rhoda) 561 nm, 0.05%, Track 3: (FITC) 488 nm, 0.045% | 4.16 | Z-stack, 0.5um steps | ZEN (blue edition) | FIJI (ImageJ) |
| 5-IMARIS (processed) | Track 1: (ToPr3) 640 nm, 0.05% Track 2: (Rhoda) 561 nm, 0.05%, Track 3: (FITC) 488 nm, 0.045% | 4.16 | Z-stack, 0.5um steps | ZEN (blue edition) | Imaris v10.1 |
| 5-OMVs-Δ*lux*-ICC | Track 1: (ToPr3) 640 nm, 0.05% Track 2: (Rhoda) 561 nm, 0.05%, Track 3: (FITC) 488 nm, 0.045% | 4.16 | Z-stack, 0.5um steps | ZEN (blue edition) | FIJI (ImageJ) |
| 5-IMARIS (processed) | Track 1: (ToPr3) 640 nm, 0.05% Track 2: (Rhoda) 561 nm, 0.05%, Track 3: (FITC) 488 nm, 0.045% | 4.16 | Z-stack, 0.5um steps | ZEN (blue edition) | Imaris v10.1 |
| Supp2-B-IgG-ICC | Track 1: (ToPr3) 640 nm, 0.05%, Track 2: (AF488) 488 nm, 0.045%, Track 3: (Rhoda) 561 nm, 0.05% | 4.16 | Snap | ZEN (blue edition) | FIJI (ImageJ) |
| Supp3-HPO-ICC | Track 1: (ToPr3) 640 nm, 0.05% Track 2: (Rhoda) 561 nm, 0.05%, Track 3: (FITC) 488 nm, 0.045% | 4.16 | Z-stack, 0.5um steps | ZEN (blue edition) | FIJI (ImageJ) |
| Supp3-IMARIS (processed) | Track 1: (ToPr3) 640 nm, 0.05% Track 2: (Rhoda) 561 nm, 0.05%, Track 3: (FITC) 488 nm, 0.045% | 4.16 | Z-stack, 0.5um steps | ZEN (blue edition) | Imaris v10.1 |
| Supp6-Galaxin-negative-HCR | Track 1: (ToPr3) 640 nm, 0.2%, 645-700, Track 2: (AF488) 488 nm, 0.2%, 400nm-635nm | 8.16 | Snap | ZEN (blue edition) | FIJI (ImageJ) |
| Supp6-Galaxin-*Δlux*-HCR | Track 1: (ToPr3) 640 nm, 0.2%, 645-700, Track 2: (AF488) 488 nm, 0.2%, 400nm-635nm | 8.16 | Snap | ZEN (blue edition) | FIJI (ImageJ) |
| Supp6-Galaxin-APO-HCR | Track 1: (ToPr3) 640 nm, 0.2%, 645-700, Track 2: (AF488) 488 nm, 0.2%, 400nm-635nm | 8.16 | Snap | ZEN (blue edition) | FIJI (ImageJ) |
| Supp6-Galaxin-WT-HCR | Track 1: (ToPr3) 640 nm, 0.2%, 645-700, Track 2: (AF488) 488 nm, 0.2%, 400nm-635nm | 8.16 | Snap | ZEN (blue edition) | FIJI (ImageJ) |

**Table S3**. Strains, plasmids and HCR probes

**BACTERIAL STRAINS**

| Common name | Species/strain | Chromosomal & plasmid | | Description | Reference |
|---|---|---|---|---|---|
| ES114 | *V. fischeri* ES114 | wild type | | wild-type squid symbiont | Boettcher & Ruby, 1990 (7) |
| ES114 pEKCB2 | *V. fischeri* ES114 | wild type | pEKCB2 | carriage of CFP label | Essocks-Burns *et al.*, 2021 (8) |
| EVS102 | *V. fischeri* ES114 | Δ*luxCDABEG* | | *lux* operon deletion (non-luminous) | Bose, Rosenberg & Stabb, 2008 (9) |
| EVS102 pVSV201 | *V. fischeri* ES114 | Δ*luxCDABEG* | pVSV201 | carriage of RFP label | Dunn *et al.* 2006 (10) |

**HCR PROBES**

| Gene name | Species | Sequences | Reference |
|---|---|---|---|
| EsGal1<br>(Molecular Technologies,<br>Catalog number ID: 4895/F218) | *E. scolopes* | GUGACUGUGGAAACAGGACGUACAACCCAGAGUUCGAAAUCUGCUGUUCU<br>GGCAAAGUAAGUCAAAGAAUCGGAAGCAUUACCAGUUGUUGUGGAACGUC<br>UGCAUACAAUAGGAUGAUUUGGAUGUGUUGUUCUGACGAAGUAAUAAGAA<br>GACCCGGAAUAAAUAUAGGGGAAUGUUGCAGAUAUAGUGCAUACGAUCCA<br>AAACAUUUUUUGUGUUGCGGUGGCCGUGUUACCAUGAAACCAGCUAAGCG<br>GUCAGCAUGUUGUGUAUAUCGUGCGUACGAUGUAGAUAAUUUUAAAUGUU<br>CUAAAAGUCGAGUCAUUUCUAAAUAAACUCGGACUCGAACAAUAUUUCAC<br>AGAAUUAACAUUUCUAAAACACAUUGUCAUCUUUAUGACUUUUUAUGUUA<br>UCUUAACUAAUUGUAUUAACUAAUAUUAUAACAACAAGUACAAAACAGAA<br>AACGAAACCAAAGUAUAUCUCGACCUAUUUUAAUUACUAUGCAAUAAAU | This work |

| | A | B | C | D | E |
|---|---|---|---|---|---|
| 1 | **Table S4.** Top 75 proteins found in adult LO central core nuclei. | | | | |
| 2 | | Accession_Number | Nuc_Rep0 | Nuc_Rep2 | Average |
| 3 | RRP42[Sepiapharaonis] | cluster_4698 | 4.70E+08 | 0 | 2.35E+08 |
| 4 | ClusterofheterogeneousnuclearribonucleoproteinU-likeprotein1isoformX3[Octopussinensis](clust | cluster_15577 | 2.95E+07 | 8.73E+07 | 5.84E+07 |
| 5 | paramyosin[Uroteuthisedulis] | cluster_2239 | 3.49E+07 | 7.88E+07 | 5.69E+07 |
| 6 | HNRNPA1_3[Sepiapharaonis] | cluster_5239 | 4.67E+07 | 6.48E+07 | 5.58E+07 |
| 7 | ClusterofhistoneH2A-like[Diaphorinacitri](cluster_12484) | cluster_12484 | 2.24E+07 | 8.07E+07 | 5.16E+07 |
| 8 | TNNT3[Sepiapharaonis] | cluster_12138 | 3.30E+07 | 6.74E+07 | 5.02E+07 |
| 9 | RP-S27Ae[Sepiapharaonis] | cluster_29045 | 5.37E+07 | 4.09E+07 | 4.73E+07 |
| 10 | FTH1[Sepiapharaonis] | cluster_11900 | 4.48E+07 | 4.60E+07 | 4.54E+07 |
| 11 | heterogeneousnuclearribonucleoproteinD-like-AisoformX3[Octopussinensis] | cluster_3078 | 3.09E+07 | 5.22E+07 | 4.16E+07 |
| 12 | HNRNPF_H[Sepiapharaonis] | cluster_5964 | 4.00E+06 | 7.29E+07 | 3.85E+07 |
| 13 | latehistoneH2B.L4-like[Carcharodoncarcharias] | cluster_21815 | 5.90E+06 | 6.97E+07 | 3.78E+07 |
| 14 | PREDICTED:annexinA7-like[Octopusbimaculoides] | cluster_10606 | 2.57E+07 | 4.97E+07 | 3.77E+07 |
| 15 | PREDICTED:universalstressproteininQAH/OASsulfhydrylase3'region-like[Octopusbimaculoides] | cluster_12956 | 4.37E+07 | 3.09E+07 | 3.73E+07 |
| 16 | hypotheticalproteinOCBIM_22022663mg[Octopusbimaculoides] | cluster_12807 | 7.00E+06 | 6.40E+07 | 3.55E+07 |
| 17 | PREDICTED:histoneH3.1-like[Propithecuscoquereli] | cluster_20320 | 6.30E+06 | 6.40E+07 | 3.52E+07 |
| 18 | unnamedproteinproduct[Sepiapharaonis] | cluster_5194 | 2.90E+07 | 4.04E+07 | 3.47E+07 |
| 19 | galaxin1[Euprymnascolopes] | cluster_14224 | 3.04E+07 | 3.86E+07 | 3.45E+07 |
| 20 | PREDICTED:C-1-tetrahydrofolatesynthase | cluster_4151 | 7.03E+06 | 5.54E+07 | 3.12E+07 |
| 21 | ClusterofH3histone[Xenopustropicalis](cluster_21855) | cluster_21855 | 6.05E+07 | 0.00E+00 | 3.03E+07 |
| 22 | tropomysin-likeprotein[Todarodespacificus] | cluster_10844 | 2.23E+07 | 3.64E+07 | 2.94E+07 |
| 23 | dystonin[Mytilusgalloprovincialis] | cluster_10997 | 2.52E+07 | 3.29E+07 | 2.91E+07 |
| 24 | PREDICTED:chromoboxproteinhomolog1-likeisoformX1[Octopusbimaculoides] | cluster_7330 | 2.09E+07 | 3.68E+07 | 2.89E+07 |
| 25 | PREDICTED:actin-relatedprotein2/3complexsubunit4[Octopusbimaculoides] | cluster_12248 | 7.03E+06 | 4.59E+07 | 2.65E+07 |
| 26 | tandem-repeatgalectin[Euprymnascolopes] | cluster_8370 | 2.67E+06 | 5.02E+07 | 2.64E+07 |
| 27 | HNRNPA1_3[Sepiapharaonis] | cluster_575 | 2.94E+07 | 2.02E+07 | 2.48E+07 |
| 28 | NKD[Sepiapharaonis] | cluster_5067 | 6.35E+06 | 4.24E+07 | 2.44E+07 |
| 29 | unnamedproteinproduct[Sepiapharaonis] | cluster_3552 | 9.00E+06 | 3.90E+07 | 2.40E+07 |
| 30 | hypotheticalproteinOCBIM_22025603mg[Octopusbimaculoides] | cluster_1036 | 2.50E+07 | 2.30E+07 | 2.40E+07 |
| 31 | Clusterofunnamedproteinproduct[Sepiapharaonis](cluster_10562) | cluster_10562 | 7.27E+06 | 4.00E+07 | 2.36E+07 |
| 32 | unnamedproteinproduct[Sepiapharaonis] | cluster_9797 | 6.40E+06 | 3.93E+07 | 2.29E+07 |
| 33 | PREDICTED:exocystcomplexcomponent4-like[Octopusbimaculoides] | cluster_9486 | 2.03E+07 | 2.35E+07 | 2.19E+07 |
| 34 | SFRS7[Sepiapharaonis] | cluster_11600 | 2.37E+07 | 2.00E+07 | 2.19E+07 |
| 35 | elongationfactor1alpha[Sepioteuthislessoniana] | cluster_10731 | 6.60E+06 | 3.64E+07 | 2.15E+07 |
| 36 | golginsubfamilyBmember1isoformX2[Octopussinensis] | cluster_2548 | 3.30E+07 | 9.76E+06 | 2.14E+07 |
| 37 | zincfingerprotein687a-like[Octopussinensis] | cluster_589 | 5.60E+06 | 3.67E+07 | 2.12E+07 |
| 38 | ARPC5[Sepiapharaonis] | cluster_11091 | 3.00E+06 | 3.78E+07 | 2.04E+07 |
| 39 | smallnuclearribonucleoproteinSmD1[Octopussinensis] | cluster_12124 | 2.35E+06 | 3.83E+07 | 2.03E+07 |
| 40 | GSN[Sepiapharaonis] | cluster_11061 | 7.24E+06 | 3.30E+07 | 2.01E+07 |
| 41 | Clusterofunnamedproteinproduct[Sepiapharaonis](cluster_12116) | cluster_12116 | 9.83E+06 | 2.90E+07 | 1.94E+07 |
| 42 | PREDICTED:U1smallnuclearribonucleoproteinC-like[Octopusbimaculoides] | cluster_13158 | 4.60E+06 | 3.40E+07 | 1.93E+07 |
| 43 | MyosincatalyticlightchainLC-1 | cluster_10870 | 8.20E+06 | 3.00E+07 | 1.91E+07 |
| 44 | unnamedproteinproduct[Sepiapharaonis] | cluster_25039 | 0 | 3.78E+07 | 1.89E+07 |
| 45 | EEF1B[Sepiapharaonis] | cluster_20574 | 4.40E+06 | 3.32E+07 | 1.88E+07 |
| 46 | ClusterofhypotheticalproteinLOTGIDRAFT_193218[Lottiagigantea](cluster_15186) | cluster_15186 | 3.35E+07 | 4.00E+06 | 1.88E+07 |
| 47 | hnRNPAB-like2protein[Doryteuthispleii] | cluster_11054 | 9.00E+06 | 2.82E+07 | 1.86E+07 |
| 48 | THOC4[Sepiapharaonis] | cluster_2730 | 6.80E+06 | 3.02E+07 | 1.85E+07 |
| 49 | cluster_10972 | cluster_10972 | 6.50E+06 | 3.03E+07 | 1.84E+07 |
| 50 | ClusterofPREDICTED:RNAbindingmotifprotein(cluster_12861) | cluster_12861 | 6.70E+06 | 3.00E+07 | 1.84E+07 |
| 51 | PREDICTED:40SribosomalproteinS26[Octopusbimaculoides] | cluster_4015 | 2.32E+06 | 3.29E+07 | 1.76E+07 |
| 52 | TGM1[Sepiapharaonis] | cluster_18430 | 2.30E+06 | 3.29E+07 | 1.76E+07 |
| 53 | TroponinI | cluster_2265 | 5.74E+06 | 2.90E+07 | 1.74E+07 |
| 54 | PREDICTED:ELAV-likeprotein1[Octopusbimaculoides] | cluster_3133 | 4.00E+06 | 2.99E+07 | 1.70E+07 |
| 55 | microtubule-associatedproteinfutschisoformX2[Octopussinensis] | cluster_8364 | 5.35E+06 | 2.82E+07 | 1.68E+07 |
| 56 | PDZandLIMdomainproteinZaspisoformX2[Octopussinensis] | cluster_9192 | 6.07E+06 | 2.74E+07 | 1.67E+07 |
| 57 | unnamedproteinproduct[Sepiapharaonis] | cluster_19153 | 8.57E+06 | 2.46E+07 | 1.66E+07 |
| 58 | RNAtranscriptvariantaadenosinedeaminase[Doryteuthisopalescens] | cluster_5422 | 2.54E+06 | 3.04E+07 | 1.65E+07 |
| 59 | PREDICTED:myelinexpressionfactor2-likeisoformX2[Octopusbimaculoides] | cluster_21188 | 5.30E+06 | 2.75E+07 | 1.64E+07 |
| 60 | tropomyosinTodp1.0102isoformX30[Octopussinensis] | cluster_180 | 2.97E+07 | 3.00E+06 | 1.64E+07 |
| 61 | glutamatedehydrogenase | cluster_10794 | 3.67E+06 | 2.89E+07 | 1.63E+07 |
| 62 | RP-L11e[Sepiapharaonis] | cluster_12236 | 0 | 3.23E+07 | 1.62E+07 |
| 63 | SET[Sepiapharaonis] | cluster_11264 | 0.00E+00 | 3.20E+07 | 1.60E+07 |
| 64 | ECHS1[Sepiapharaonis] | cluster_5414 | 6.90E+06 | 2.50E+07 | 1.60E+07 |
| 65 | PREDICTED:KHdomain-containing | cluster_2575 | 3.00E+06 | 2.88E+07 | 1.59E+07 |
| 66 | cathepsinZ[Octopussinensis] | cluster_13970 | 7.86E+06 | 2.39E+07 | 1.59E+07 |
| 67 | PREDICTED:serine/arginine-richsplicingfactor12-likeisoformX2[Octopusbimaculoides] | cluster_9198 | 2.00E+06 | 2.96E+07 | 1.58E+07 |
| 68 | actin-relatedprotein3[Octopussinensis] | cluster_13089 | 3.65E+06 | 2.79E+07 | 1.58E+07 |
| 69 | PREDICTED:proteindisulfide-isomeraseA4-likeisoformX1[Octopusbimaculoides] | cluster_898 | 8.05E+06 | 2.30E+07 | 1.55E+07 |
| 70 | Clusterofmajorvaultprotein[Octopussinensis](cluster_13391) | cluster_13391 | 5.25E+06 | 2.57E+07 | 1.55E+07 |
| 71 | PREDICTED:smallnuclearribonucleoproteinSmD2[Octopusbimaculoides] | cluster_27288 | 6.20E+06 | 2.47E+07 | 1.55E+07 |
| 72 | RP-SAe[Sepiapharaonis] | cluster_5179 | 4.52E+06 | 2.60E+07 | 1.53E+07 |
| 73 | cluster_4109 | cluster_4109 | 4.67E+06 | 2.58E+07 | 1.52E+07 |
| 74 | chitotriosidase[Euprymnascolopes] | cluster_626 | 2.50E+06 | 2.79E+07 | 1.52E+07 |
| 75 | PREDICTED:interleukinenhancer-bindingfactor2homologisoformX2[Octopusbimaculoides] | cluster_2060 | 3.40E+06 | 2.65E+07 | 1.50E+07 |
| 76 | ClusterofHSPA1s[Sepiapharaonis](cluster_11716) | cluster_11716 | 5.92E+06 | 2.38E+07 | 1.49E+07 |
| 77 | actin-relatedprotein2/3complexsubunit2[Octopussinensis] | cluster_11760 | 3.50E+06 | 2.59E+07 | 1.47E+07 |

*Yellow highlighting indicates the ranking of galaxin abundance among the nuclear proteins.
Complete proteome for **Table *S*4** can be found in Figshare. .

| | A | B | C | D | E | F |
|---|---|---|---|---|---|---|
| 1 | **Table S5.** Top 75 proteins found in OMVs from WT and Δ*lux Vibrio (Aliivibrio) fischeri*. | | | | | |
| 2 | | Accession Number | VF_Ref | Gene Name | OMVs-Δ*lux* | OMVs-WT |
| 3 | Outer membrane protein OS=Aliivibrio fischeri (strain ATCC 700601 / ES114) OX=312309 GN=VF_1085 PE=4 SV=2 | Q5E5W6 | VF_1085 | | 4.33E+08 | 1.86E+09 |
| 4 | Outer membrane protein U porin OmpU OS=Aliivibrio fischeri (strain ATCC 700601 / ES114) OX=312309 GN=ompU PE=4 SV=1 | Q5E7M6 | VF_0475 | ompU | 6.92E+07 | 3.87E+08 |
| 5 | Long-chain fatty acid transport protein OS=Aliivibrio fischeri (strain ATCC 700601 / ES114) OX=312309 GN=VF_1812 PE=3 SV=1 | Q5E3T9 | VF_1812 | | 1.79E+07 | 2.83E+08 |
| 6 | Outer membrane protein beta-barrel domain-containing protein OS=Aliivibrio fischeri (strain ATCC 700601 / ES114) OX=312309 GN=VF_0897 PE=4 SV=1 | Q5E6F4 | VF_0897 | | 7.03E+06 | 2.54E+08 |
| 7 | Heat shock protein HslJ OS=Aliivibrio fischeri (strain ATCC 700601 / ES114) OX=312309 GN=hslJ PE=4 SV=1 | Q5E6J0 | VF_0861 | hslJ | 5.22E+07 | 1.82E+08 |
| 8 | DUF1425 domain-containing protein OS=Aliivibrio fischeri (strain ATCC 700601 / ES114) OX=312309 GN=VF_1136 PE=4 SV=1 | Q5E5R5 | VF_1136 | | 1.37E+08 | 1.62E+08 |
| 9 | Lipoprotein, putative OS=Aliivibrio fischeri (strain ATCC 700601 / ES114) OX=312309 GN=VF_0697 PE=4 SV=1 | Q5E704 | VF_0697 | | 1.70E+08 | 1.21E+08 |
| 10 | Transport channel OS=Aliivibrio fischeri (strain ATCC 700601 / ES114) OX=312309 GN=tolC PE=3 SV=1 | Q5E2L8 | VF_2233 | tolC | 7.33E+07 | 1.12E+08 |
| 11 | Porin domain-containing protein OS=Aliivibrio fischeri (strain ATCC 700601 / ES114) OX=312309 GN=VF_1011 PE=4 SV=1 | Q5E640 | VF_1011 | | 3.06E+07 | 1.02E+08 |
| 12 | Conserved outer membrane protein OS=Aliivibrio fischeri (strain ATCC 700601 / ES114) OX=312309 GN=yfeN PE=4 SV=1 | Q5E6Y2 | VF_0719 | yfeN | 1.80E+08 | 8.73E+07 |
| 13 | Flagellin OS=Aliivibrio fischeri (strain ATCC 700601 / ES114) OX=312309 GN=flaB PE=3 SV=1 | Q5E3N6 | VF_1865 | flaB | 2.83E+08 | 7.26E+07 |
| 14 | Bifunctional UDP-sugar hydrolase/5'-nucleotidase OS=Aliivibrio fischeri (strain ATCC 700601 / ES114) OX=312309 GN=ushA PE=3 SV=1 | Q5E6S3 | VF_0778 | ushA | 5.71E+07 | 7.12E+07 |
| 15 | Lipoprotein OS=Aliivibrio fischeri (strain ATCC 700601 / ES114) OX=312309 GN=VF_1137 PE=4 SV=1 | Q5E5R4 | VF_1137 | | 7.63E+07 | 6.91E+07 |
| 16 | Vitamin B12 transporter BtuB OS=Aliivibrio fischeri (strain ATCC 700601 / ES114) OX=312309 GN=btuB PE=3 SV=1 | Q5E216 | VF_2435 | btuB | 5.93E+07 | 6.76E+07 |
| 17 | Peptidoglycan-associated lipoprotein OS=Aliivibrio fischeri (strain ATCC 700601 / ES114) OX=312309 GN=pal PE=3 SV=1 | Q5E688 | VF_0963 | pal | 3.02E+07 | 6.34E+07 |
| 18 | Outer membrane protein beta-barrel domain-containing protein OS=Aliivibrio fischeri (strain ATCC 700601 / ES114) OX=312309 GN=VF_1499 PE=4 SV=1 | Q5E4Q2 | VF_1499 | | 2.32E+08 | 6.31E+07 |
| 19 | Outer membrane protein beta-barrel domain-containing protein OS=Aliivibrio fischeri (strain ATCC 700601 / ES114) OX=312309 GN=VF_1437 PE=4 SV=1 | Q5E4W4 | VF_1437 | | 1.39E+07 | 6.24E+07 |
| 20 | Lipoprotein OS=Aliivibrio fischeri (strain ATCC 700601 / ES114) OX=312309 GN=VF_1569 PE=4 SV=1 | Q5E4I2 | VF_1569 | | 2.75E+07 | 6.05E+07 |
| 21 | Outer membrane protein beta-barrel domain-containing protein OS=Aliivibrio fischeri (strain ATCC 700601 / ES114) OX=312309 GN=VF_2255 PE=4 SV=1 | Q5E2J6 | VF_2255 | | 7.47E+07 | 6.04E+07 |
| 22 | Outer membrane lipoprotein Blc OS=Aliivibrio fischeri (strain ATCC 700601 / ES114) OX=312309 GN=blc PE=3 SV=1 | Q5DZ84 | VF_A0842 | blc | 3.28E+07 | 5.72E+07 |
| 23 | Immunogenic protein OS=Aliivibrio fischeri (strain ATCC 700601 / ES114) OX=312309 GN=VF_0274 PE=4 SV=1 | Q5E877 | VF_0274 | | 4.46E+07 | 5.72E+07 |
| 24 | PhaC PHA synthase OS=Aliivibrio fischeri (strain ATCC 700601 / ES114) OX=312309 GN=VF_1981 PE=4 SV=1 | Q5E3C0 | VF_1981 | | | 5.54E+07 |
| 25 | Flagellin OS=Aliivibrio fischeri (strain ATCC 700601 / ES114) OX=312309 GN=flaE PE=3 SV=1 | Q5E3N9 | VF_1862 | flaE | 5.30E+07 | 4.75E+07 |
| 26 | Flagellin OS=Aliivibrio fischeri (strain ATCC 700601 / ES114) OX=312309 GN=flaC PE=3 SV=1 | Q5E3N7 | VF_1864 | flaC | 3.83E+07 | 4.61E+07 |
| 27 | Outer membrane porin F OS=Aliivibrio fischeri (strain ATCC 700601 / ES114) OX=312309 GN=VF_A1164 PE=4 SV=1 | Q5DYB2 | VF_A1164 | | 1.47E+07 | 4.52E+07 |
| 28 | DUF1499 domain-containing protein OS=Aliivibrio fischeri (strain ATCC 700601 / ES114) OX=312309 GN=VF_2126 PE=4 SV=1 | Q5E2X5 | VF_2126 | | 1.68E+07 | 4.21E+07 |
| 29 | Flagellin OS=Aliivibrio fischeri (strain ATCC 700601 / ES114) OX=312309 GN=flaA PE=3 SV=1 | Q5E3N5 | VF_1866 | flaA | 2.79E+07 | 4.21E+07 |
| 30 | Lipoprotein, putative OS=Aliivibrio fischeri (strain ATCC 700601 / ES114) OX=312309 GN=VF_0843 PE=4 SV=1 | Q5E6K8 | VF_0843 | | 2.62E+07 | 4.09E+07 |
| 31 | Cytochrome c OS=Aliivibrio fischeri (strain ATCC 700601 / ES114) OX=312309 GN=VF_0863 PE=4 SV=1 | Q5E6I8 | VF_0863 | | 1.07E+08 | 4.03E+07 |
| 32 | Peptidoglycan-binding protein CsiV OS=Aliivibrio fischeri (strain ATCC 700601 / ES114) OX=312309 GN=VF_A0458 PE=4 SV=1 | Q5E0B8 | VF_A0458 | | 2.56E+07 | 4.01E+07 |
| 33 | Flagellin OS=Aliivibrio fischeri (strain ATCC 700601 / ES114) OX=312309 GN=flaD PE=3 SV=1 | Q5E3N8 | VF_1863 | flaD | 6.44E+07 | 3.94E+07 |
| 34 | Outer membrane protein Slp OS=Aliivibrio fischeri (strain ATCC 700601 / ES114) OX=312309 GN=VF_1710 PE=4 SV=1 | Q5E441 | VF_1710 | | 2.41E+07 | 3.78E+07 |
| 35 | Thiol:disulfide interchange protein OS=Aliivibrio fischeri (strain ATCC 700601 / ES114) OX=312309 GN=dsbA PE=3 SV=1 | Q5E1P8 | VF_2553 | dsbA | 3.87E+07 | 3.76E+07 |
| 36 | Protein YgiW OS=Aliivibrio fischeri (strain ATCC 700601 / ES114) OX=312309 GN=VF_1977 PE=4 SV=1 | Q5E3C4 | VF_1977 | | 8.66E+06 | 3.63E+07 |
| 37 | Lipoprotein, putative OS=Aliivibrio fischeri (strain ATCC 700601 / ES114) OX=312309 GN=VF_1888 PE=4 SV=1 | Q5E3L3 | VF_1888 | | 1.66E+07 | 3.60E+07 |
| 38 | Lipid/polyisoprenoid-binding YceI-like domain-containing protein OS=Aliivibrio fischeri (strain ATCC 700601 / ES114) OX=312309 GN=VF_1480 PE=4 SV=[illegible] | Q5E4S1 | VF_1480 | | 1.82E+07 | 3.50E+07 |
| 39 | Uncharacterized protein OS=Aliivibrio fischeri (strain ATCC 700601 / ES114) OX=312309 GN=VF_A0410 PE=4 SV=1 | Q5E0G6 | VF_A0410 | | | 3.39E+07 |
| 40 | Elastase 2 OS=Aliivibrio fischeri (strain ATCC 700601 / ES114) OX=312309 GN=VF_A0273 PE=3 SV=1 | Q5E0V3 | VF_A0273 | | | 3.31E+07 |
| 41 | Penicillin-binding protein activator LpoA OS=Aliivibrio fischeri (strain ATCC 700601 / ES114) OX=312309 GN=lpoA PE=3 SV=1 | Q5E2P0 | VF_2211 | lpoA | 3.65E+07 | 3.31E+07 |
| 42 | Autoinducer 2-binding periplasmic protein LuxP OS=Aliivibrio fischeri (strain ATCC 700601 / ES114) OX=312309 GN=rbsB PE=3 SV=1 | Q5E4V4 | VF_1447 | rbsB | 5.19E+06 | 3.25E+07 |
| 43 | Flagellar hook-associate protein 3, FlgL OS=Aliivibrio fischeri (strain ATCC 700601 / ES114) OX=312309 GN=flgL PE=3 SV=1 | Q5E3N4 | VF_1867 | flgL | 2.88E+07 | 3.23E+07 |
| 44 | TIGR04219 family outer membrane beta-barrel protein OS=Aliivibrio fischeri (strain ATCC 700601 / ES114) OX=312309 GN=VF_0308 PE=4 SV=1 | Q5E843 | VF_0308 | | 9.94E+06 | 3.18E+07 |
| 45 | DUF2066 domain-containing protein OS=Aliivibrio fischeri (strain ATCC 700601 / ES114) OX=312309 GN=VF_1925 PE=4 SV=1 | Q5E3H6 | VF_1925 | | 3.86E+07 | 3.10E+07 |
| 46 | Peptidase family M16 OS=Aliivibrio fischeri (strain ATCC 700601 / ES114) OX=312309 GN=VF_0542 PE=3 SV=1 | Q5E7F9 | VF_0542 | | 2.54E+07 | 3.06E+07 |
| 47 | Possible trypsin protease OS=Aliivibrio fischeri (strain ATCC 700601 / ES114) OX=312309 GN=VF_B0035 PE=4 SV=1 | Q5DY69 | VF_B0035 | | 3.42E+07 | 2.97E+07 |
| 48 | Tol-Pal system protein TolB OS=Aliivibrio fischeri (strain ATCC 700601 / ES114) OX=312309 GN=tolB PE=3 SV=1 | Q5E689 | VF_0962 | tolB | 3.03E+07 | 2.95E+07 |
| 49 | Outer membrane protein assembly factor BamE OS=Aliivibrio fischeri (strain ATCC 700601 / ES114) OX=312309 GN=bamE PE=3 SV=1 | Q5E3A2 | VF_1999 | bamE | | 2.91E+07 |
| 50 | Conserved protein OS=Aliivibrio fischeri (strain ATCC 700601 / ES114) OX=312309 GN=VF_A0818 PE=4 SV=1 | Q5DZA8 | VF_A0818 | | 3.07E+07 | 2.87E+07 |
| 51 | Outer-membrane lipoprotein LolB OS=Aliivibrio fischeri (strain ATCC 700601 / ES114) OX=312309 GN=lolB PE=3 SV=1 | Q5E6T5 | VF_0766 | lolB | 1.50E+07 | 2.84E+07 |
| 52 | Lipoprotein, putative OS=Aliivibrio fischeri (strain ATCC 700601 / ES114) OX=312309 GN=VF_1181 PE=4 SV=1 | Q5E5M0 | VF_1181 | | 1.26E+07 | 2.82E+07 |
| 53 | Cell division coordinator CpoB OS=Aliivibrio fischeri (strain ATCC 700601 / ES114) OX=312309 GN=ybgF PE=3 SV=1 | Q5E687 | VF_0964 | ybgF | 3.76E+07 | 2.81E+07 |
| 54 | Cytochrome c OS=Aliivibrio fischeri (strain ATCC 700601 / ES114) OX=312309 GN=VF_A0407 PE=4 SV=1 | Q5E0G9 | VF_A0407 | | | 2.78E+07 |
| 55 | DUF3466 family protein OS=Aliivibrio fischeri (strain ATCC 700601 / ES114) OX=312309 GN=VF_1290 PE=4 SV=1 | Q5E5B1 | VF_1290 | | 1.23E+07 | 2.72E+07 |
| 56 | Peptidyl-prolyl cis-trans isomerase OS=Aliivibrio fischeri (strain ATCC 700601 / ES114) OX=312309 GN=VF_0721 PE=3 SV=1 | Q5E6Y0 | VF_0721 | | 2.11E+07 | 2.67E+07 |
| 57 | Outer membrane protein C OS=Aliivibrio fischeri (strain ATCC 700601 / ES114) OX=312309 GN=VF_1795 PE=3 SV=1 | Q5E3V6 | VF_1795 | | 1.10E+07 | 2.66E+07 |
| 58 | Outer membrane protein beta-barrel domain-containing protein OS=Aliivibrio fischeri (strain ATCC 700601 / ES114) OX=312309 GN=VF_A0939 PE=4 SV=1 | Q5DYY7 | VF_A0939 | | 2.68E+07 | 2.66E+07 |
| 59 | Predicted outer membrane lipoprotein OS=Aliivibrio fischeri (strain ATCC 700601 / ES114) OX=312309 GN=ybaY PE=4 SV=1 | Q5E4H5 | VF_1576 | ybaY | 5.54E+06 | 2.54E+07 |
| 60 | Lipoprotein, putative OS=Aliivibrio fischeri (strain ATCC 700601 / ES114) OX=312309 GN=VF_A0269 PE=4 SV=1 | Q5E0V7 | VF_A0269 | | | 2.51E+07 |
| 61 | Lipoprotein, putative OS=Aliivibrio fischeri (strain ATCC 700601 / ES114) OX=312309 GN=VF_0983 PE=4 SV=1 | Q5E668 | VF_0983 | | 1.76E+06 | 2.49E+07 |
| 62 | Flagellar hook-associated protein 2 OS=Aliivibrio fischeri (strain ATCC 700601 / ES114) OX=312309 GN=fliD PE=3 SV=1 | Q5E3P1 | VF_1860 | fliD | 2.19E+07 | 2.47E+07 |
| 63 | Lipoprotein OS=Aliivibrio fischeri (strain ATCC 700601 / ES114) OX=312309 GN=VF_0722 PE=4 SV=1 | Q5E6X9 | VF_0722 | | 2.89E+07 | 2.36E+07 |
| 64 | Lipoprotein, putative OS=Aliivibrio fischeri (strain ATCC 700601 / ES114) OX=312309 GN=VF_0693 PE=4 SV=1 | Q5E708 | VF_0693 | | 1.33E+07 | 2.33E+07 |
| 65 | Putative ATP-dependent zinc protease domain-containing protein OS=Aliivibrio fischeri (strain ATCC 700601 / ES114) OX=312309 GN=VF_A0277 PE=4 SV[illegible] | Q5E0U9 | VF_A0277 | | 2.85E+07 | 2.30E+07 |
| 66 | ATP-dependent Zn protease OS=Aliivibrio fischeri (strain ATCC 700601 / ES114) OX=312309 GN=VF_0946 PE=4 SV=1 | Q5E6A5 | VF_0946 | | 1.75E+07 | 2.29E+07 |
| 67 | Conserved secreted protein OS=Aliivibrio fischeri (strain ATCC 700601 / ES114) OX=312309 GN=VF_0291 PE=4 SV=1 | Q5E860 | VF_0291 | | 2.56E+07 | 2.27E+07 |
| 68 | Small ribosomal subunit protein uS17 OS=Aliivibrio fischeri (strain ATCC 700601 / ES114) OX=312309 GN=rpsQ PE=3 SV=1 | Q5E8A6 | VF_0245 | rpsQ | | 2.26E+07 |
| 69 | Peptidylprolyl isomerase OS=Aliivibrio fischeri (strain ATCC 700601 / ES114) OX=312309 GN=VF_2396 PE=4 SV=1 | Q5E255 | VF_2396 | | 1.74E+07 | 2.26E+07 |
| 70 | Maltose operon periplasmic protein OS=Aliivibrio fischeri (strain ATCC 700601 / ES114) OX=312309 GN=VF_2271 PE=4 SV=1 | Q5E2I0 | VF_2271 | | 9.09E+06 | 2.25E+07 |
| 71 | Molybdate ABC transporter, periplasmic binding protein ModA OS=Aliivibrio fischeri (strain ATCC 700601 / ES114) OX=312309 GN=modA2 PE=4 SV=1 | Q5E4Z9 | VF_1402 | modA2 | 1.58E+07 | 2.21E+07 |
| 72 | Outer membrane protein beta-barrel domain-containing protein OS=Aliivibrio fischeri (strain ATCC 700601 / ES114) OX=312309 GN=VF_A0287 PE=4 SV=1 | Q5E0T9 | VF_A0287 | | 1.39E+07 | 2.19E+07 |
| 73 | Flagellar hook-associated protein 1 OS=Aliivibrio fischeri (strain ATCC 700601 / ES114) OX=312309 GN=flgK PE=3 SV=1 | Q5E3N3 | VF_1868 | flgK | 1.93E+07 | 2.18E+07 |
| 74 | DUF2860 domain-containing protein OS=Aliivibrio fischeri (strain ATCC 700601 / ES114) OX=312309 GN=VF_1073 PE=4 SV=1 | Q5E5X8 | VF_1073 | | 1.43E+07 | 2.13E+07 |
| 75 | Hypothetical outer membrane protein OS=Aliivibrio fischeri (strain ATCC 700601 / ES114) OX=312309 GN=VF_0089 PE=4 SV=1 | Q5E8R2 | VF_0089 | | 2.02E+07 | 2.08E+07 |
| 76 | Putrescine-binding periplasmic protein OS=Aliivibrio fischeri (strain ATCC 700601 / ES114) OX=312309 GN=potD2 PE=3 SV=1 | Q5E583 | VF_1318 | potD2 | 1.07E+07 | 2.06E+07 |
| 77 | LPS-assembly lipoprotein LptE OS=Aliivibrio fischeri (strain ATCC 700601 / ES114) OX=312309 GN=rlpB PE=3 SV=1 | Q5E6U9 | VF_0752 | rlpB | 1.77E+07 | 2.03E+07 |

*yellow highlighting indicates the proteins that are absent from OMVs isolated from the Δ*lux* strain.
Complete proteome for **Table *S*5** can be found in Figshare.
